# Cholesterol Flattens Ripple-Like Bilayers by Removing Thin Regions, Not by Increasing Lipid Chain Order

**DOI:** 10.64898/2026.12.23.776322

**Authors:** Suvi Heinonen, Matthew Davies, Artturi Koivuniemi, Alex Bunker, Mikko Karttunen

## Abstract

Cholesterol suppresses the ripple phase of saturated phospholipid bilayers, but how this is linked to the chain conformations of individual lipids is not resolved. We simulated 1:9 dimyristoylphosphatidylglycerol (DMPG)/dimyristoylphosphatidylcholine (DMPC) bilayers containing 0–50 mol% cholesterol at 297 K, near the experimental main transition of the cholesterol-free mixture, in seven all-atom systems of 4096 lipids followed for 5.15 *µ*s each, and classified the phospholipids by their chain conformations over the final 50 ns using unsupervised machine learning (ML). Cholesterol removes the thin regions of the ripple-like bilayer and ordered and splayed lipids have different preferred positions around the sterol. Thin regions cover 57% of the cholesterol-free bilayer, shrink gradually, and are absent at 33 and 50 mol%; cholesterol is found in them at about half its mean areal density. Even though cholesterol suppresses the ripple-like regions, the mean gauche fraction stays at 14–15.5% across the series. Ordered lipids are found preferentially at the smooth face of the sterol ring system, and splayed lipids, 4–5% of the phospholipids in the planar bilayers, at one of its edges. Such a bilayer can thus lose its ripple-like morphology and still differ from lipid to lipid in its time-averaged chain conformations.

## 1 Introduction

Cholesterol is an essential component of eukaryotic cell membranes and of many liposomal products [1, 2]. It controls lipid organization, chain order and packing [3–5] and thereby membrane fluidity, elasticity, thickness and permeability [3, 4, 6], which influence the physical stability and biological interactions of liposomal formulations [1, 2, 7, 8]. One membrane structure that cholesterol affects strongly is the ripple phase (*P_β_′*), which certain disaturated phospholipids form between the gel (*L_β_′*) and the liquid crystalline (*L_α_*) phase and which shows periodic modulations of height and thickness [9–16]. For dipalmitoylphosphatidylcholine (DPPC), heating from the gel phase gives only the stable, asymmetric ripple, whereas cooling from the fluid phase gives, in proportions that depend on the cooling protocol, an additional metastable ripple of nearly twice the wavelength that coexists with it [17, 18]. Cholesterol reduces the ripple amplitude, increases the repeat distance, and ultimately suppresses the phase [12, 19–22]. For DPPC, a cholesterol-induced modulated phase distinct from *P _β_′* has also been reported at about 15–20 mol% cholesterol [23]. The calorimetric pretransition is abolished above about 5 mol% cholesterol [24], yet ripple structures persist and are found even below the pretransition temperature of the pure lipid [12, 22]. How these changes in membrane morphology are linked to cholesterol–lipid interactions and to the chain conformations of individual lipids is not resolved.

Cholesterol orders fluid bilayers, fluidizes gel-like lipids, and at high concentrations induces the liquid-ordered phase [4, 25–28]. The molecule is not symmetric: its ring system has a smooth *α* face and a rough *β* face that carries two methyl groups. In simulations, saturated chains next to the smooth face are more ordered and more tightly packed than chains next to the rough face [4, 29]. The methyl groups are nevertheless needed for the full effect: a sterol without them tilts more and orders and condenses saturated bilayers less [30, 31], induces a different lateral organization [32], and has a slightly weaker condensing power in experiments [33]. In mixtures of saturated and unsaturated lipids, contacts of cholesterol with the saturated lipid favor the smooth face [5, 34] and contacts with the unsaturated lipid the rough face [5]. Bilayers ordered by cholesterol are also not uniform: simulations found hexagonally packed, cholesterol-poor clusters of saturated chains surrounded by cholesterol-rich regions [5, 35], and neutron scattering indicated highly ordered domains within the liquid-ordered phase [36]. How the conformations of individual chains are distributed in such bilayers, and how they relate to the position of a lipid at the sterol, is not known.

Simulations have characterized the ripple phase of phosphatidylcholines and their mixtures [37–41] and have shown that system size is crucial for ripple formation [41, 42]. With cholesterol, a mesoscopic model of DMPC gave a temperature–composition phase diagram in which cholesterol converts the ripple phase into the liquid-ordered phase [43], and a later coarse-grained study showed a gradual loss of the ripple near 20 mol% and a slight preference of cholesterol for thicker domains [44]. Such models do not resolve chain conformations or the faces of the sterol. All-atom simulations of cholesterol in rippled bilayers have so far used 256 DPPC lipids with 15–30 mol% cholesterol [45]. An atomistic account of how cholesterol modulates the ripple structure therefore remains incomplete, particularly at low cholesterol concentrations, which are important for the ripple behavior [12, 20, 22]. Machine learning has been used to classify individual lipid configurations as fluid or gel [41, 46, 47], and a hidden Markov model to assign lipids to liquid-ordered and liquid-disordered regions [5].

Here, we performed multi-microsecond all-atom MD simulations of large bilayers composed of DMPC and DMPG, which differ only in their headgroup, with 0 to 50 mol% cholesterol. Fully hydrated DMPG/DMPC bilayers form the *P_β′_* phase and undergo chain melting near the temperature studied here [11, 48]. Using the ML-based conformational analysis framework of Davies et al. [41], we identify and physically characterize phospholipid chain motifs, follow their populations and spatial organization across the cholesterol series, and relate them to cholesterol contacts and to the position of the phospholipids at the sterol. The series comprises seven compositions of 4096 lipids, each simulated for 5.15 *µ*s, ten times longer per system than our earlier 4096-lipid simulations of DPPC [41]. We find that cholesterol removes the thin regions of the ripple-like bilayer without changing its mean chain order, and that ordered and splayed lipids have different preferred positions around the sterol.

## 2 Methods

### 2.1 Description of the systems

In total, seven DMPG/DMPC systems with varying cholesterol concentrations were studied (see Table 1). The initial system configurations were created using the CHARMM-GUI membrane builder tool [49–52]. Each membrane system contained 4,096 lipids (including cholesterol) hydrated with 204,800 water molecules (50 per lipid). Potassium ions were added to neutralize the charge from the anionic DMPG headgroups. The DMPG:DMPC ratio was set to 1:9 in all systems; this ratio is based on the liposomal formulation consisting of DMPC/DMPG/cholesterol which was studied by Beck et al. [53]. Because the DMPG:DMPC ratio was held fixed and matched pure-component controls were not included, this design characterizes cholesterol-dependent behavior in the mixture.

**Table 1:** Details of the membrane compositions with the number of molecules for each lipid type in the membrane (cholesterol (CHOL), DMPG and DMPC) and the potassium ions (POT) in the aqueous phase. The DMPG molecules were in their deprotonated state (-1). The mole percentages are reported for cholesterol, DMPG and DMPC along with the cholesterol:lipid ratio (CHOL:lipid). The total simulation time at the target temperature (297 K) is also given for each system.

| System | #CHOL | #DMPG (mol%) | #DMPC (mol%) | #POT | CHOL:lipid | Time (µs) |
|---|---|---|---|---|---|---|
| A – 0 mol% | 0 | 410 (10.0) | 3,686 (90.0) | 410 | - | 5.15 |
| B – 4.0 mol% | 164 | 394 (9.6) | 3,538 (86.4) | 394 | 1:24 | 5.15 |
| C – 11.0 mol% | 450 | 364 (8.9) | 3,282 (80.1) | 364 | 1:8 | 5.15 |
| D – 20.0 mol% | 820 | 328 (8.0) | 2,948 (72.0) | 328 | 1:4 | 5.15 |
| E – 25.0 mol% | 1,024 | 308 (7.5) | 2,764 (67.5) | 308 | 1:3 | 5.15 |
| F – 33.0 mol% | 1,352 | 274 (6.7) | 2,470 (60.3) | 274 | 1:2 | 5.15 |
| G – 50.0 mol% | 2,048 | 204 (5.0) | 1,844 (45.0) | 204 | 1:1 | 5.15 |

### 2.2 Molecular dynamics simulations

The membranes were first equilibrated in the fluid phase using the isothermal-isobaric (NpT) ensemble in 1 bar pressure and at 325 K temperature for a total of 22 ns using the Berendsen barostat [54] and the v-rescale thermostat [55]. This initial equilibration was followed by simulations at the target temperature of 297 K until 5.1 *µ*s using the Parrinello-Rahman barostat [56, 57]; see Table S2 for the details. To assess equilibration, the area per lipid and approximate degree of undulation (standard deviation of the phospholipid C2 atom in the *z*-axis) were used as indicators. Undulation takes significantly longer to reach a plateau (*≈*2 *µ*s) than the area (*<*500 ns) in all systems which deviate from planarity, and continues to vary slowly even thereafter (Fig. S1). For the final 50 ns of each simulation (“production run” in Table S2), all other simulation parameters were kept identical, but we switched to Langevin dynamics to maintain a uniform temperature throughout the system despite considerable membrane surface fluctuations. In total, the simulation time for each system at 297 K was 5.15 *µ*s (Table 1), which was found to be sufficient to produce ripple-like structures.

All MD simulations were performed using GROMACS-2023.3 [58, 59] with the CHARMM36 force field [60, 61], and the CHARMM-compatible TIP3P water model [62, 63] and ion parameters [64]. The equations of motion were integrated with a time step of 2 fs (1 fs for the first 2 ns of equilibration; Table S2), using the leap-frog algorithm up to 5.1 *µ*s at 297 K. For the final 50 ns, stochastic dynamics [65] with an inverse friction constant of 2 ps was used. Bonds involving hydrogen atoms were constrained using the P-LINCS algorithm [66]. The cut-off distance for the van der Waals interactions and the short-range part of the electrostatic interactions was set to 1.2 nm. The long-range part of the electrostatic interactions was computed with smooth Particle-Mesh Ewald (PME) [67, 68]. The Lennard-Jones forces were set to smoothly change to 0 between 1.0 nm and 1.2 nm. Trajectories were preprocessed using GROMACS (versions 2023.3 and 2024.2). Trajectory analyses were performed on the final 50 ns using Python scripts with the MDAnalysis package [69, 70].

### 2.3 Analysis

#### 2.3.1 Structural conformational identification

We used unsupervised ML to identify and group phospholipids according to the local structures in their acyl chains. These local structures were quantified using a mixed three-body radial-angular correlation function (*g*_3_) [71]. The methodology is described in detail in the original article by Davies et al. [41], where it was applied to categorize lipid motifs in the DPPC *P_β_′* phase. Here, the intramolecular distributions were generated using the carbon atoms of the tails, resulting in a total of 22814 distributions, one for each phospholipid. Because each distribution is accumulated over the whole 50 ns window, a motif label describes the conformational ensemble of a lipid over that window rather than its instantaneous conformation [41]. Each distribution consisted of 201 radial bins spanning 1 nm and 101 angular bins. Since the systems differed in size, a single volume value was used for the normalization of each lipid’s distribution across all systems to maintain consistency.

The similarity of these distributions was compared using the Structural Similarity Index Metric (SSIM) [72], resulting in a 22814 *×* 22814 similarity matrix. Dimensionality reduction was achieved by employing t-distributed Stochastic Neighbor Embedding (t-SNE) of the similarity matrix [73] with a perplexity of 30, an early exaggeration of 4 and a random initialization. Hierarchical Density-Based Spatial Clustering of Applications with Noise (HDBSCAN) [74] with a minimum cluster size of 75 was used to identify clusters in the reduced dimensional data. Lipids labelled as noise by HDBSCAN were left unassigned and were omitted from the motif-specific analyses. Cluster membership was validated a posteriori: the members of each cluster were examined for consistency with the structural characteristics of that cluster (tail order, tail splay, and *g*_3_ distribution). For t-SNE, each row of the SSIM matrix was used as the feature vector of one lipid. A principal component analysis (PCA) was used as a complementary projection of the cluster assignments. t-SNE, PCA and HDBSCAN were run with scikit-learn 1.5.2.

#### 2.3.2 Bilayer properties

Membrane rippling/undulation was quantified using three metrics, the overall surface deviation, local surface height offset, and the bilayer thickness. Firstly, overall surface deviation, *σ_z_*, was computed as the standard deviation of the phospholipid C2 atom (see Fig. S2) position distribution in the *z*-direction per leaflet in each system,

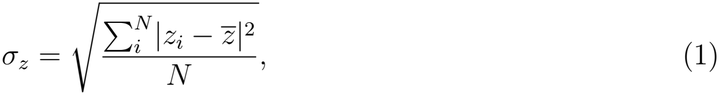

where *z_i_* is the *z*-coordinate of the C2 atom of phospholipid *i*, *z̄* is the mean C2 height of the leaflet, and *N* is the number of C2 positions. This was calculated per leaflet and gives an overall indication of the degree of undulation in that leaflet.

For the local surface height offset and bilayer thickness, the *MembraneCurvature* toolkit [75] was used. To reduce the effect of the PC/PG lipid headgroup orientation, the leaflet surfaces were defined using the central carbon atom of phospholipid (C2) and cholesterol oxygen (O3) (Fig. S2). The analysis outputs a two-dimensional binned surface grid, where each *xy*-grid cell contains the average *z*-coordinate value of the atoms within that cell. The number of grid cells was determined separately for each system based on the simulation box dimensions, with *∼*15 Å grid spacing both in the *x*- and *y*-directions. The local surface height offset was then calculated across the surface using the extracted *z*-coordinate values as

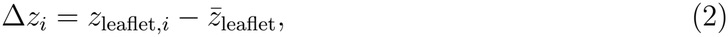

where *i* denotes the respective grid cell and *z̄*_leaflet_ is the mean over all grid cells of the leaflet. The offset was calculated separately for each leaflet. Similarly, the bilayer thickness was determined as

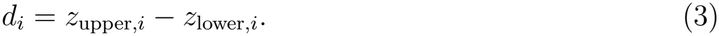

Grid cells were classified as thin (*d <* 31.5 Å) or thick (*d >* 31.5 Å). The threshold is the midpoint between the 2nd and 98th percentiles of the thickness distribution of the cholesterol-free system, and the same value was applied to all systems. Cholesterol O3 atoms and phospholipid C2 atoms were assigned the thickness of the grid cell at their *xy*-position. Cross-leaflet contacts were counted between the heavy atoms of phospholipid tails and cholesterol in one leaflet and those in the opposite leaflet, using a cutoff of 4.5 Å. The time-averaged counts were mapped onto the *xy*-plane.

#### 2.3.3 Properties of individual lipids

We used two parameters to describe the nature of the conformational motifs identified with the above-described clustering analysis: 1) tail splay angle and 2) tail order. The lipid tail splay angle (*ψ*) was determined as the angle between the terminal carbon atoms in the *sn*-1 and *sn*-2 tails and the central carbon atom (C214-C2-C314 angle; see Fig. S2). The tail order was defined as the percentage of lipid-tail dihedral angles in gauche conformation. Gauche rotamers were classified either as gauche+ (30*^◦^ ≤ ϕ ≤* 90*^◦^*) or gauche- (270*^◦^ ≤ ϕ ≤* 330*^◦^*) [29].

The lipid-cholesterol interactions were analyzed separately for each of the motifs by computing the number of hydrogen bonds and number of contacts. A hydrogen bond between cholesterol and phospholipid molecules was considered to exist when the distance between donor and acceptor atoms was less than 3.0 Å and the donor-hydrogen-acceptor angle was greater than 150*^◦^* [76]. The number of same-leaflet contacts between the lipid tail heavy atoms (i.e., carbon atoms and carbonyl oxygens) and the cholesterol heavy atoms was determined. A cholesterol atom was considered a neighbor if it was within a cutoff distance of 4.5 Å of any lipid tail atom, and each neighbor atom was counted as one contact.

Phospholipid-cholesterol interactions were further examined by computing the planar, two-dimensional spatial distribution of phospholipid C2 atoms around cholesterol, following an approach similar to that of Martinez-Seara et al. [32]. In our case, each cholesterol was centered at the origin with its C13 atom, and the cholesterol molecules were aligned with the *y*-axis defined by the vectors connecting the C2-C4 and C12-C14 atom pairs, while the C13-C3 vector was constrained to the *z*-axis, therefore giving an *x*- and *y*-direction perpendicular and parallel to the cholesterol ring system, respectively (see Fig. S3 for atom naming). Polar angles (*θ*) were then determined for C2 atom positions located within a lateral (*xy*) distance of 6 Å of the cholesterol C13 atoms. The angles were defined relative to the positive *y*-axis (*θ* = 0*^◦^*), to increase clockwise, and span from -180*^◦^* to +180*^◦^*.

## 3 Results

### 3.1 Cholesterol-dependent changes in membrane morphology

#### 3.1.1 Surface undulations and thickness in the cholesterol-free membrane

At 297 K, the cholesterol-free DMPG/DMPC membrane exhibits pronounced surface undulations and a ripple-like pattern of thin and thick regions without clear uniaxial periodicity (Fig. 1a–d). The 2nd and 98th percentiles of local bilayer thickness *d* are approximately 22 and 41 Å, respectively. Thin regions (*d <* 31.5 Å) occupy approximately 57% of the projected area (Fig. 2). Thin regions coincide with elevated time-averaged cross-leaflet contact counts (Fig. S4). The two peaks in the thickness distribution are separated by approximately 15 Å (Fig. S5b), about the length of one extended myristoyl chain. As shown in Section 3.2.2, thin regions also contain many phospholipids with ordered chains. Together, these observations indicate that chains of the two leaflets overlap in the thin regions of the simulated bilayers. We did not determine the depth or prevalence of this overlap, or whether it corresponds to the minor side of the experimental ripple, and we therefore distinguish regions by thickness.

**Figure 1:**
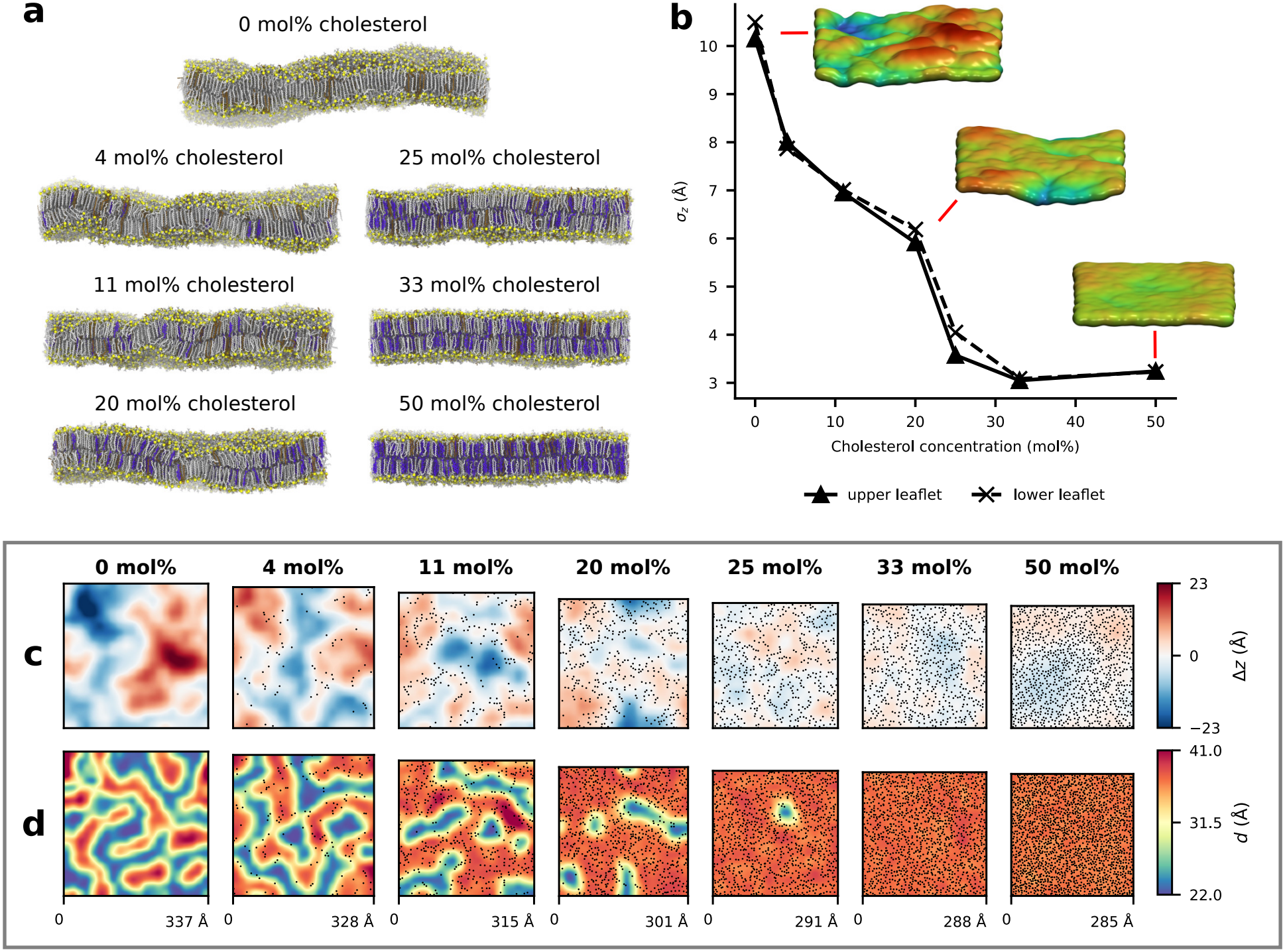
The DMPG/DMPC membranes display reduced surface undulations and loss of thin regions (*d <* 31.5 Å) with increasing cholesterol concentration. a) Snapshots at the end of simulation (*t* = 5.15 *µ*s). White: DMPC molecules; brown: DMPG; violet: cholesterol, and yellow: the phosphorus atoms. Solvent has been omitted for clarity. b) Height variation of each leaflet surface, quantified as the pooled standard deviation of the phospholipid C2 atom positions along *z* (*σ_z_*, Eq. 1). This measure includes bilayer undulations as well as thickness variations. Visualizations: deviations of the upper leaflet surface for the systems containing 0, 20, and 50 mol% cholesterol. c) Average surface height offset (Δ*z*) of the upper leaflet surface (defined based on phospholipid C2 and cholesterol O3 atoms) from the center of the leaflet. Average centers of mass (COM) positions of cholesterol molecules in the upper leaflet are plotted onto each map as black rectangles. d) Average membrane thickness (*d*) over the final 50 ns. Black dots mark the average COM positions of cholesterol molecules. The average simulation box length in *x*-axis is shown at the bottom of each thickness plot.

**Figure 2:**
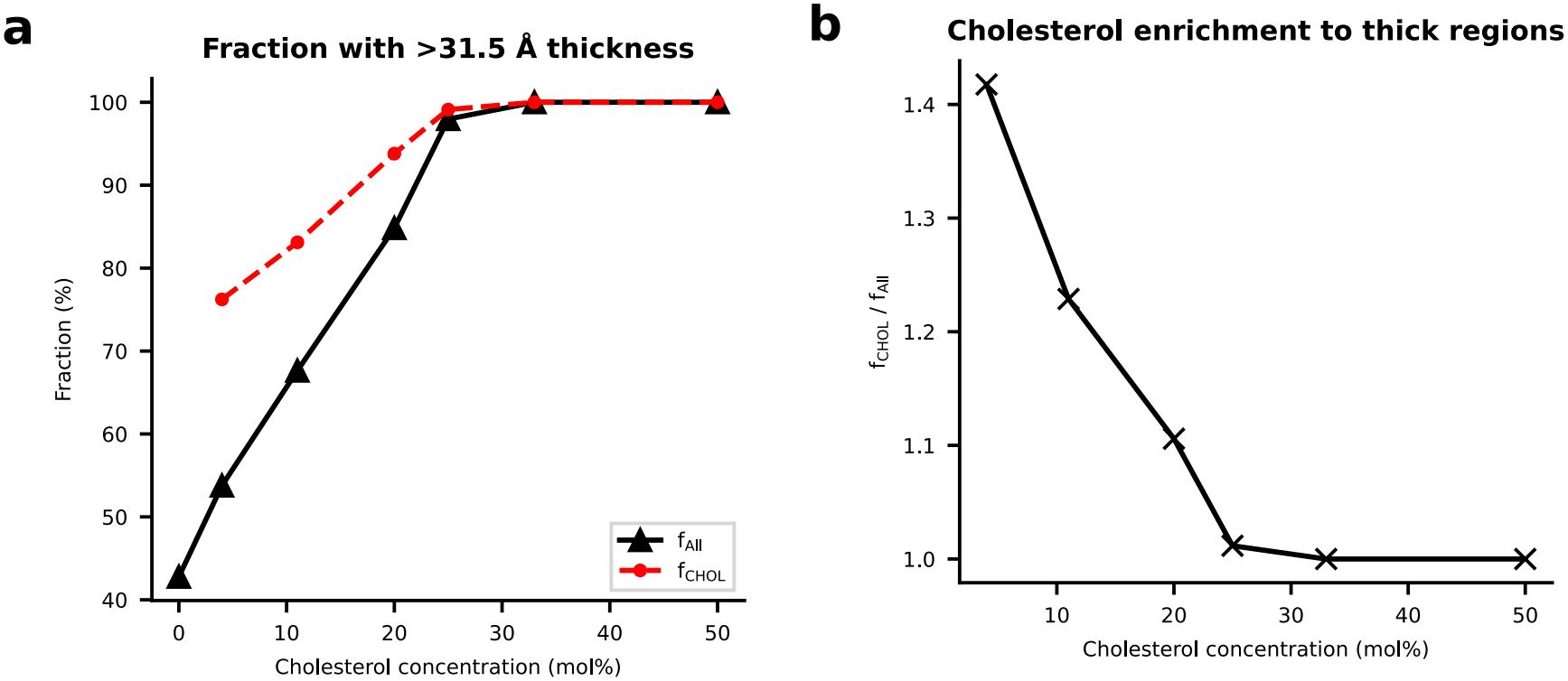
Cholesterol enrichment to thick membrane regions (defined as *d* > 31.5 Å) based on grid-based membrane thickness data that considers both leaflets, with corresponding thickness distributions shown in Fig. S5. a) Fraction of membrane grid cells (f_All_) and fraction of cholesterol hydroxyl oxygen positions (f_CHOL_) associated with membrane thickness values exceeding 31.5 Å. b) Cholesterol enrichment to membrane grid cells (i.e., membrane regions) with high thickness. The enrichment ratio has been calculated by dividing the fraction of cholesterol positions associated with thick regions with overall fraction of membrane grid cells with high thickness (f_CHOL_ / f_All_).

The standard deviation *σ_z_* of phospholipid C2 heights is approximately 10 Å in each leaflet (Eq. 1; Fig. 1b). For comparison, the first two harmonics of the averaged freeze-fracture STM profile of fully hydrated DMPC at 23 *^◦^*C, amplitudes 1.1 *±* 0.3 and 0.3 *±* 0.1 nm from the Table 1 in Ref. [77], imply a root-mean-square (RMS) height variation about the mean of 8 *±* 2 Å. In partially hydrated DMPC at 18 *^◦^*C, X-ray diffraction yielded a peak-to-valley height of 18.2 Å for the headgroup electron-density maxima [14]. An ideal triangular profile of this height would have an RMS variation of 5.3 Å. These values provide height scales, not matched ripple amplitudes. Both experiments concern pure DMPC, and the X-ray sample also differs from the simulation in hydration and temperature. In addition, *σ_z_* (Fig. S1b) includes bilayer undulations and local thickness variations without isolating a periodic component.

#### 3.1.2 Thin regions become less prevalent with increasing cholesterol

Cholesterol changes both membrane thickness and surface undulations. The area fraction of the thin regions decreases gradually with cholesterol content. Thin regions occupy approximately 57, 46, 32, 15, and 2% of the area at 0, 4, 11, 20, and 25 mol% cholesterol, respectively, and are absent at 33 and 50 mol% (Figs. 1d and 2a). At 25 mol% a single localized thin region remains. In the following, we refer to the systems with 0–20 mol% cholesterol as rippled, to the 25 mol% system as nearly planar, and to the 33 and 50 mol% systems as planar. The value of *σ_z_* decreases from approximately 10 Å at 0 mol% to 6 Å at 20 mol% and to 3–4 Å at 25 mol% and above (Fig. 1b). Because *σ_z_* varies by a few Å within single trajectories (Fig. S1b), we do not interpret the individual steps of this decrease.

At 33 and 50 mol% cholesterol, no ripple-like deformations or regions thinner than 31.5 Å remain (Figs. 1 and 2a), and the contact maps show no localized regions of strongly elevated cross-leaflet contacts (Fig. S4). The decrease of thin area to 2% at 25 mol% and its absence at 33 mol% are consistent with, although at slightly higher cholesterol content than, the results of experimental studies of saturated phosphatidylcholine membranes, which have reported that the *P_β′_* phase disappears at cholesterol concentrations ranging from approximately 15 to 20 mol%, depending on the study [12, 19–21]. A cholesterol-induced modulated phase distinct from *P_β′_* has also been reported for DPPC at about 15–20 mol% [23]. Gradual changes in membrane morphology are also consistent with previous experimental reports, where cholesterol has been shown to modulate properties such as the ripple repeat distance and amplitude [12, 19–21, 23]. Another parallel is the effect of cholesterol on interdigitated gel phases: ethanol-induced interdigitation of DPPC is prevented by 20 mol% cholesterol [78], lysolipid-induced interdigitation by 10 mol% [79], and cholesterol also prevents the interdigitated phase of phosphatidylethanols [80].

#### 3.1.3 Cholesterol is enriched in thicker membrane regions

Figure 1d shows mean cholesterol center-of-mass positions on the thickness maps. To quantify enrichment, we compared the fraction of cholesterol hydroxyl oxygen (O3) positions in thick regions (*d >* 31.5 Å) with the fraction of projected area occupied by those regions (Fig. 2). At 11 mol%, thick regions contain approximately 83% of cholesterol O3 positions but occupy only about 68% of the area. The enrichment ratio is approximately 1.23 (Fig. 2b). Cholesterol is thus depleted, but not excluded, from thin regions. Both the gradual loss of the ripple structure, and a slight preference of cholesterol for thicker domains were also reported for a coarse-grained DMPC/cholesterol model [44].

The thickness distributions sampled at cholesterol O3 positions peak near 37 Å across the cholesterol-containing systems (Fig. S5b). The peak alone, however, does not identify the thickness of greatest enrichment. At 11 mol%, the pooled O3-associated height offsets are more narrowly distributed around the mean leaflet height than the offsets of the whole surface (Fig. S5a). The pooled offsets do not resolve preferences relative to each leaflet’s outward direction, and height alone does not establish local flatness.

### 3.2 Phospholipid conformational motifs and their spatial organization

#### 3.2.1 Five conformational motifs differ in chain order and splay

In the data from the seven compositions, we identified the four motifs previously identified and described for pure DPPC [41]: ordered (*L*_o_), disordered (*L*_d_), splayed ordered (*L*_o,s_) and splayed disordered (*L*_d,s_). A new fifth motif, constrained disordered (*L*_d,c_), occurs at every composition, whereas *L*_o,s_ and *L*_d_ are essentially absent at 33 and 50 mol% (Figs. 3 and 4, Table S3). These labels describe phospholipid conformational ensembles over the final 50 ns rather than instantaneous conformations or distinct thermodynamic phases. In particular, *L*_o_ and *L*_d_ should not be confused with the liquid-ordered and liquid-disordered phases.

**Figure 3:**
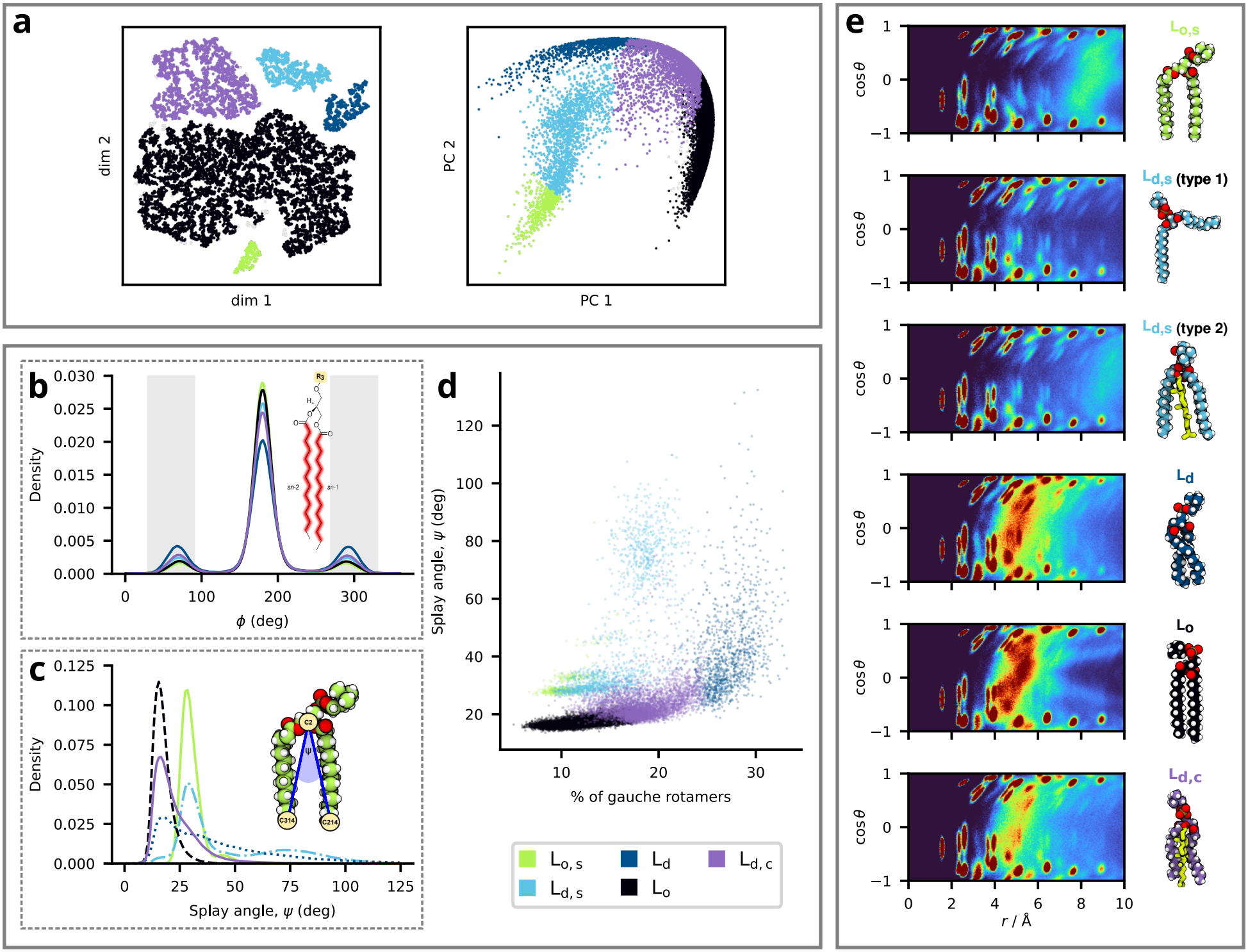
The five conformational motifs. The labels denote chain-conformation motifs and not the liquid-ordered and liquid-disordered phases. Common color map is given below d). Panel a): t-SNE embedding (left) and a complementary PCA projection (right), using the same cluster labels in both representations. Outliers are colored light gray but visual inspection shows these belong to the *L*_o_ cluster. They were not manually included and they were omitted from further analysis. b) Acyl chain dihedral angle (*ϕ*) distributions for each lipid motif averaged over lipids for both chains and over cholesterol concentrations. Bonds considered in the analysis are highlighted in red in the inset. The dihedral angles classified as gauche+ (30*^◦^ ≤ ϕ ≤* 90*^◦^*) or gauche- (270*^◦^ ≤ ϕ ≤* 330*^◦^*) are highlighted in gray in the plot; these angles were used to assess the percentage of tail gauche rotamers in panel d. c) Splay angle (*ψ*) distributions of each lipid motif averaged over all cholesterol concentrations. d) Lipid tail splay angles vs. tail order measured as the percentage of tail gauche rotamers. Both *sn*-1 and *sn*-2 tail were considered, and the results are plotted as per-lipid time-averaged values. e) Example *g*_3_ distributions and molecular configurations. The constrained motif (*L*_d,c_) and the splayed disordered subtype found at high cholesterol concentrations (*L*_d,s_, Type 2) are depicted with cholesterol molecules (yellow). Note that here, *θ* is the angular coordinate of *g*_3_ and is unrelated to the polar angle *θ* of Fig. 8.

**Figure 4:**
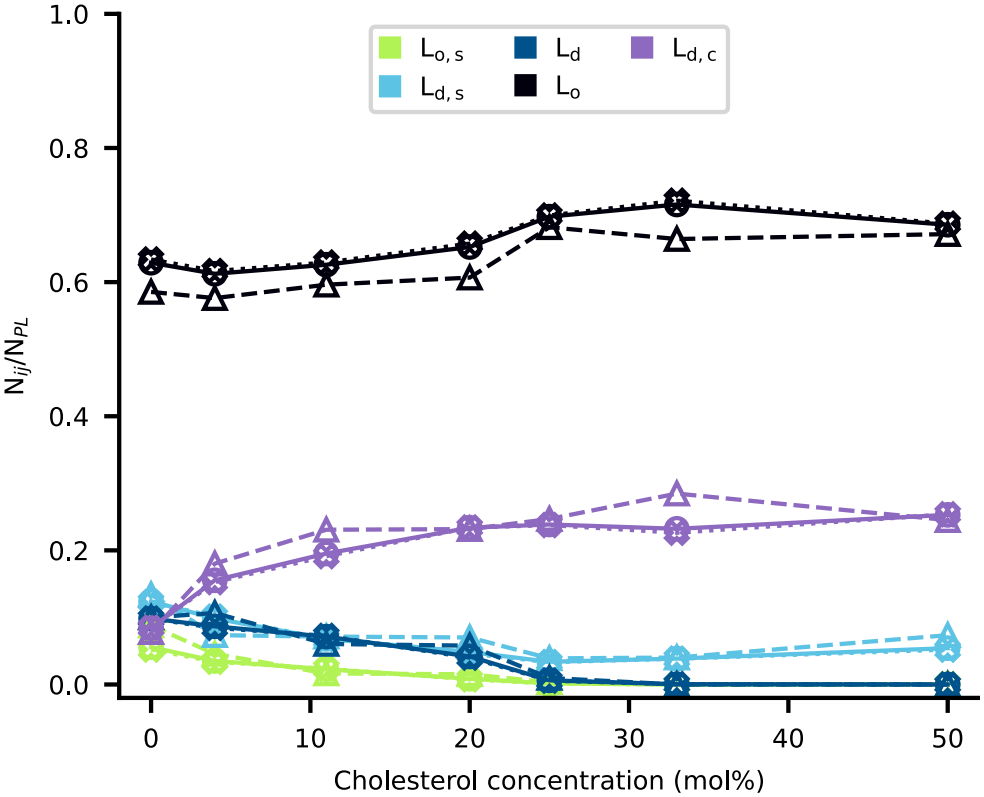
Fraction of phospholipids assigned to each conformational motif at each cholesterol concentration. Fractions are calculated separately for DMPC (*×*), DMPG (*△*), and all phospholipids combined (*◦*), using the corresponding total phospholipid counts as denominators. DMPC and DMPG follow the same trends as the combined bilayer, apart from a small systematic offset in the *L*_o_ fraction (see text and Table S3). structurally distinguishable subtypes within *L*_d,s_.

A posteriori characterization of the individual lipids verified that the assigned clusters indeed represent distinguishable combinations of tail splay and chain conformational order (Fig. 3b–e). Tail order was quantified as the per-lipid time-averaged fraction of tail dihedral angles classified as gauche, with the atom selection and position-resolved distributions provided in Fig. S6. The disordered *L*_d_ lipids have the highest average percentage of tail gauche rotamers (27.1%), while the *L*_o,s_ lipids have the lowest (10.5%) (Fig. 3b, Table S4). Furthermore, near the glycerol end of the *sn*-1 tail (position *γ*_5_), *L*_o,s_ has a markedly higher gauche frequency than *L*_o_, whereas *L*_d,s_ and *L*_d_ are similar and with next highest frequencies after *L*_o,s_ (Fig. S6b). The *L*_d,c_ motif has an intermediate mean fraction of gauche dihedrals, 18.4%, compared with 12.5% for *L*_o_ and 27.1% for *L*_d_ (Table S4). The *L*_d,s_ motif is likewise intermediate (15.9%). These values can be set against infrared measurements on specifically deuterated DPPC. Fluid DPPC has about 20% gauche conformers at chain positions 4, 10 and 13 and about 30% at position 6, or 3.6–4.2 gauche bonds per chain, whereas liquid-ordered DPPC with 33 mol% cholesterol has 1.2 [81, 82]. The *L*_d_ motif, with 27.1% gauche over the 12 dihedrals counted here (about 3.3 per chain), is thus fluid-like, and the *L*_o_ motif (12.5%, about 1.5 per chain) lies in the range of cholesterol-ordered chains. The lipid and the temperature differ from ours, so the comparison sets the scale of the labels and is not a validation. The splay-angle distribution of *L*_d,c_ peaks in the same low-angle range as that of *L*_o_ but is broader and right-skewed (Fig. 3c). *L*_d,c_ thus combines greater chain conformational disorder than *L*_o_ with relatively restricted tail separation. This combination is what the label “constrained” refers to, and the motif occurs in both cholesterol-free and cholesterol-containing membranes.

In addition, and importantly, the *L*_d,s_ lipids contain two subpopulations, one of which appears to have a distinctively high splay angle (Fig. 3d). The distinct high-splay subtype (time-averaged *ψ >* 50*^◦^*, Type 1 in Fig. 3e) is found only in the systems that contain thin regions, from 0 to 25 mol% cholesterol (Fig. S7), and shows pronounced separation of the two acyl tails. The moderately splayed subtype (*ψ <* 50*^◦^*) is Type 2 in Fig. 3e. The two *L*_d,s_ subtypes were recognized by structural inspection after clustering and were not resolved as separate clusters. In summary, the analysis identifies five principal conformational motifs, with two

#### 3.2.2 Motif abundance and localization in thin and thick regions

All five conformational motifs were found from 0 to 25 mol% cholesterol (Fig. 4, Table S3). At 0 mol% cholesterol, most lipids were identified as *L*_o_, accounting for approximately 63% of all phospholipids, followed by *L*_d,s_ (*∼* 12%), *L*_d_ (*∼* 10%), *L*_d,c_ (*∼* 8%), and *L*_o,s_ (*∼* 6%), while 1% of the phospholipids were unclassified (noise points). The DMPG and DMPC ripple components follow the same trends (Fig. 4, Table S3), with small offsets: the fraction of DMPG lipids in the *L*_o_ motif is systematically lower than that of DMPC in all seven systems (by about 2–6 percentage points; 61.9% vs. 65.8% when pooled over all systems), and at 0 mol% cholesterol the fraction of phospholipids assigned to the splayed ordered *L*_o,s_ motif is higher for DMPG than for DMPC (8.8% versus 5.2%). At 4–25 mol% the numbers of DMPG *L*_o,s_ lipids are small (18, 6, 5, and 1), and the difference has the same sign at 4, 20, and 25 mol% and the opposite sign at 11 mol% (Table S3). These offsets are headgroup-associated differences within the same bilayer.

As a characteristic behavior, the four minority motifs occupy distinct locations within the ripple, whereas *L*_o_ is found throughout (Figs. 5 and S8). This organization is especially apparent in the system containing 0 mol% cholesterol, where membrane rippling is most pronounced. In this system, the splayed variants *L*_o,s_ and *L*_d,s_ are associated predominantly with thin regions: approximately 95% and 84%, respectively, occupy positions with membrane thickness below 31.5 Å (Fig. S9). The high-splay *L*_d,s_ subpopulation (*ψ >* 50*^◦^*) is concentrated in thin regions, whereas other *L*_d,s_ lipids are also found in thicker regions, particularly as the cholesterol concentration, and with it the area of thick regions, increases (Fig. S10).

**Figure 5:**
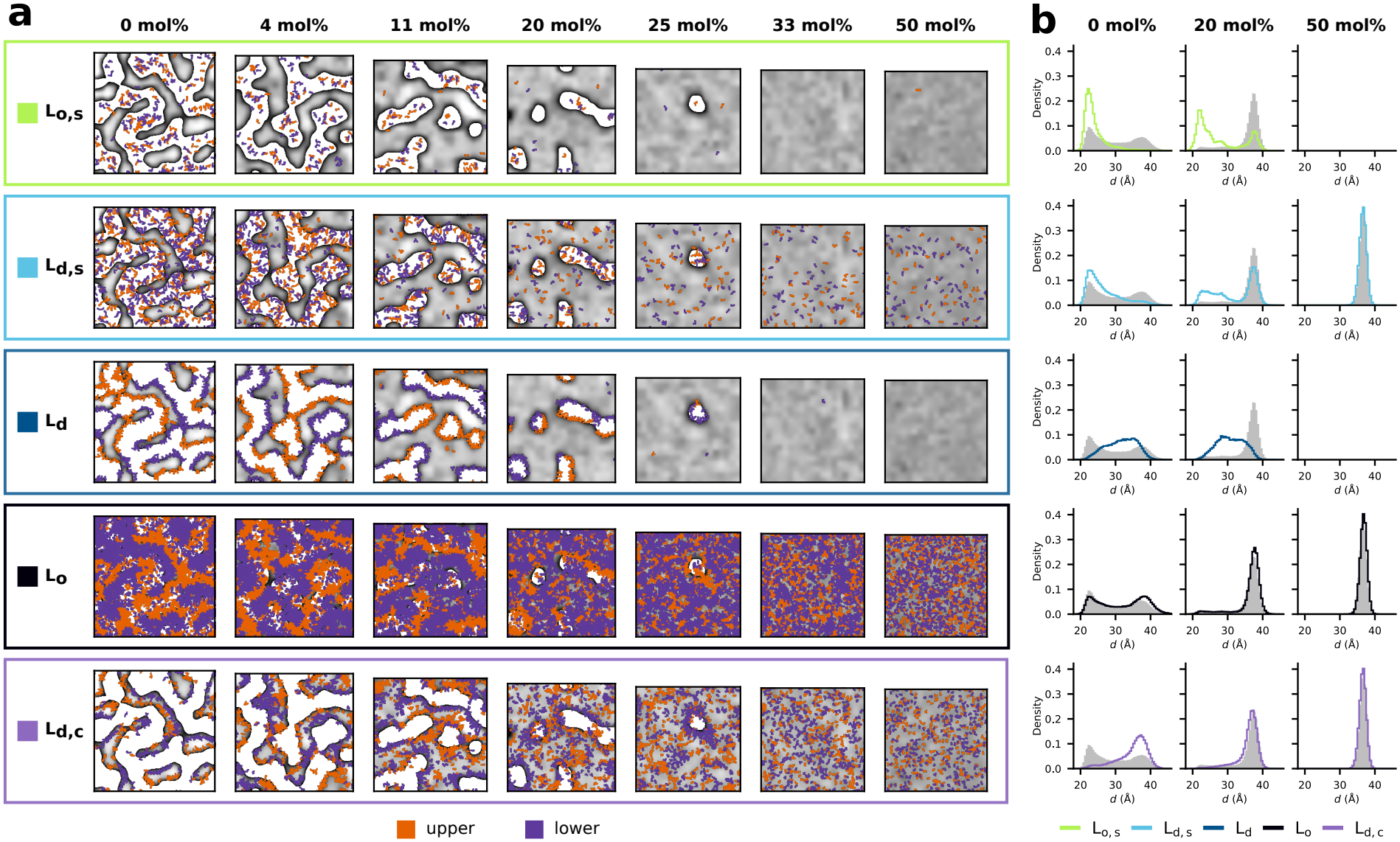
a) Average atom *xy*-positions for each of the lipid motifs in the upper (orange) and lower (violet) leaflets overlaid on the membrane thickness map. Regions with membrane thickness below 31.5 Å are colored white. b) Distributions of local membrane thicknesses (*d*) at the positions of phospholipid central C2 atoms at 0, 20 and 50 mol%. The local values are plotted for each lipid motif with respective color, while the overall distribution of membrane thickness values has been plotted as gray filled histograms. A figure showing all the respective distributions in the full concentration range can be found in Fig. S8.

The boundaries surrounding the thin membrane regions tend to be lined with disordered *L*_d_ lipids (Fig. 5a). The thickness values associated with this motif form a broad distribution approximately centered at the 31.5 Å threshold, between the two main peaks, unlike all other lipids which have one or two (local) maxima in the thin region, thick region or both (Fig. 5b). The local thickness values sampled at the positions of ordered *L*_o_ lipids span both peaks of the membrane thickness distribution (Fig. 5b). At 0 mol%, 53% of *L*_o_ positions are in thick regions and 47% in thin regions (Fig. S9a). Thick and thin regions make up 43% and 57% of the projected area in this system (*f*_All_, Fig. 2a), which gives an enrichment ratio of approximately 1.2 for *L*_o_ (Fig. S9b). *L*_o_ lipids are thus present in both thin and thick regions. Because *L*_o_ is the majority motif, *L*_o_ lipids in thin regions (*≈* 29% of all phospholipids at 0 mol% cholesterol) outnumber the *L*_o,s_ and *L*_d,s_ lipids located there (*≈* 16%).

The fifth variant, *L*_d,c_, is enriched in thicker membrane regions. At 0 mol%, 80% of these lipids reside in thick regions. At 11 mol%, where the enrichment ratio of cholesterol is 1.23, the ratio is approximately 1.10 for *L*_o_ and 1.30 for *L*_d,c_ (Figs. 2b and S9b). Lipid positioning in the thickness maps (Fig. 5) and in the motif maps (Fig. 6) further shows that in the rippled membranes, part of the *L*_d,c_ population lies next to the *L*_d_ lipids that line the thin regions. Together, these distributions show that *L*_o,s_ and *L*_d,s_ are concentrated in thin regions, *L*_d_ at their boundaries, and *L*_d,c_ in thick regions, whereas *L*_o_, the majority motif, is found throughout. A comparable spatial segregation of ordered, disordered, and splayed lipid populations was reported for the simulated ripple phase of DPPC [41]. The boundaries between thin and thick regions can be interpreted as internal interfaces within the membrane. In the rippled systems, the boundary localization of *L*_d_ and of part of the *L*_d,c_ population is spatially reminiscent of line-active components [83, 84].

**Figure 6:**
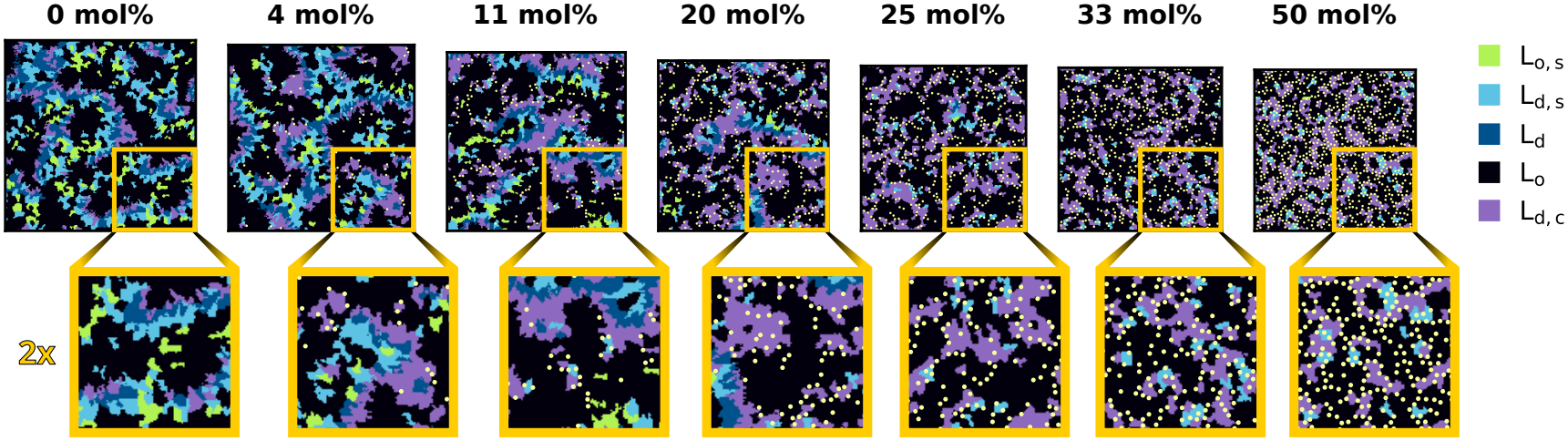
Time-averaged spatial distributions of the five identified lipid motifs and cholesterol molecules in the upper membrane leaflet at each cholesterol concentration studied. A 2*×* enlarged view highlights the positioning of cholesterol relative to the lipid motifs. The average phospholipid atom positions have been projected onto the *xy*-plane using nearest-neighbor interpolation. Average cholesterol COM positions are overlaid on the resulting maps.

#### 3.2.3 Cholesterol-dependent redistribution of the motifs

Increasing the cholesterol concentration gradually alters the ratios of the structural motifs in the ripple (Fig. 4). The fractions of the splayed motifs *L*_o,s_ and *L*_d,s_, which are found predominantly in thin regions up to 11 mol% cholesterol (Fig. S9a), and of the disordered *L*_d_ motif which lines their boundaries, decrease steadily as cholesterol is added to the rippled membranes. Comparison between 0 and 20 mol% of cholesterol shows that the proportion of *L*_o,s_ lipids decreases from 6 to 1%, while for *L*_d,s_ the percentage decreases from 12 to 5%, and for *L*_d_ from 10 to 4%. In relative terms, the steepest decrease for the *L*_d_ and *L*_o,s_ lipid motifs occurs between 20 and 25 mol% (from 4.2 to 0.6% and from 0.9 to 0.2%, respectively), coinciding with the decrease of thin area from 15 to 2% (Fig. 2a). Even though cholesterol changes the ratios of the lipid motifs, the mean gauche fraction stays at 14–15.5% across the series (Table S4). That is, the lipid motifs found in the thick regions do not change with increasing cholesterol, only their relative abundance changes.

Conversely, the *L*_o_ fraction is higher in the nearly planar and planar systems than in the ripple-like ones, and the *L*_d,c_ fraction rises up to 20 mol% and then stays constant. The fraction of *L*_o_ remains fairly constant (approximately 61–65%) in rippled membranes and increases to 70% at 25 mol% cholesterol, where only a small localized thickness defect remains in the membrane. The fraction of phospholipids assigned to *L*_d,c_ increases from 8.4% without cholesterol to 15.5% at 4 mol% and 23.4% at 20 mol%, and remains at approximately 23–25% at higher concentrations (Fig. 4, Table S3). The largest increase occurs between 0 and 4 mol%, where the *L*_d,c_ fraction nearly doubles while the thick-region area grows only from 43 to 54% of the membrane (Fig. 2a). Between 4 and 20 mol% the increase accompanies the growing prevalence of thick membrane regions, in which *L*_d,c_ is enriched in the rippled systems (Fig. S9). The spatial maps place *L*_d,c_ near *L*_o_/*L*_d_ boundaries as well as within thicker regions (Figs. 5 and 6). The motif remains abundant at 33 and 50 mol%, where *L*_d_ is essentially absent, which shows that it is not restricted to order–disorder boundaries. The average COM positions of cholesterol, superimposed on the visualization of lipid motif organization in the upper leaflet, indicate that cholesterol associates primarily with *L*_o_ and *L*_d,c_ lipids in rippled membranes (Fig. 6).

At 33 and 50 mol% cholesterol, three principal motifs remain represented in the conformational ensemble classification of the planar bilayers: *L*_o_, *L*_d,s_, and *L*_d,c_ (Fig. 4). Their representation in the final 50 ns analysis window shows that the phospholipids of the planar bilayers still differ in their time-averaged chain conformations. The motifs are more spatially interspersed than in the rippled systems (Figs. 5 and 6). The *L*_o_ and *L*_d,c_ fractions are approximately 69–72% and 23–25%, respectively, while the *L*_d,s_ fraction is 3.9% at 33 mol% cholesterol and 5.4% at 50 mol%. These *L*_d,s_ lipids belong to the moderately splayed subtype, with time-averaged *ψ <* 50° (Figs. S7 and S10). Their occurrence at both concentrations shows that splayed conformational motifs are not restricted to ripple-like membranes.

### 3.3 Phospholipid-cholesterol interactions

#### 3.3.1 Contact fractions and normalized hydrogen bonding differ among motifs

To further quantify how the structural motifs relate to phospholipid–cholesterol interactions, we analyzed both the number of contacts and hydrogen bonding between each lipid motif and cholesterol. For each motif, we computed the fraction of lipids whose acyl tails interacted with cholesterol. An interaction was defined using two criteria: (i) the presence of at least one contact within a 4.5 Å cutoff and (ii) the presence of more than 25 contacts within the same cutoff. The first metric reflects how often at least one cholesterol resides in the vicinity of lipid tails, while the second reports the likelihood of more extensive tail-mediated interactions with one or more cholesterol molecules.

Figure 7a shows, that when the cholesterol content is below 25 mol%, the fraction of *L*_d,c_ lipids with cholesterol in close proximity is consistently at least 16 percentage points above other motifs. Figure 7a also shows that the *L*_d,c_ and *L*_d,s_ lipids reach essentially complete cholesterol association at lower concentrations (at 33 mol%) than the *L*_o_ lipids (at 50 mol%) which are the major component. In contrast, extensive tail-cholesterol interactions are rare in rippled membranes for all lipid motifs with fractions of <0.10 (Figure 7b). At 25 mol% and above, as the ripple structure disappears, this fraction increases steadily with cholesterol concentration. Furthermore, the data reveal clear differences between lipid motifs in cholesterol-rich membranes: the highest fractions of extensive tail-mediated interactions occur for *L*_d,s_, followed by *L*_d,c_ and then *L*_o_. At 50 mol% of cholesterol, 42% of all clustered phospholipids have extensive interaction with cholesterol. Approximately 71% of *L*_d,s_ lipids, 55% of *L*_d,c_ lipids, and 35% of *L*_o_ lipids have more than 25 contacts with cholesterol. A lipid whose tails are apart exposes more chain surface to its neighbors, so a fixed contact threshold is reached more readily by splayed lipids at a given local composition.

**Figure 7:**
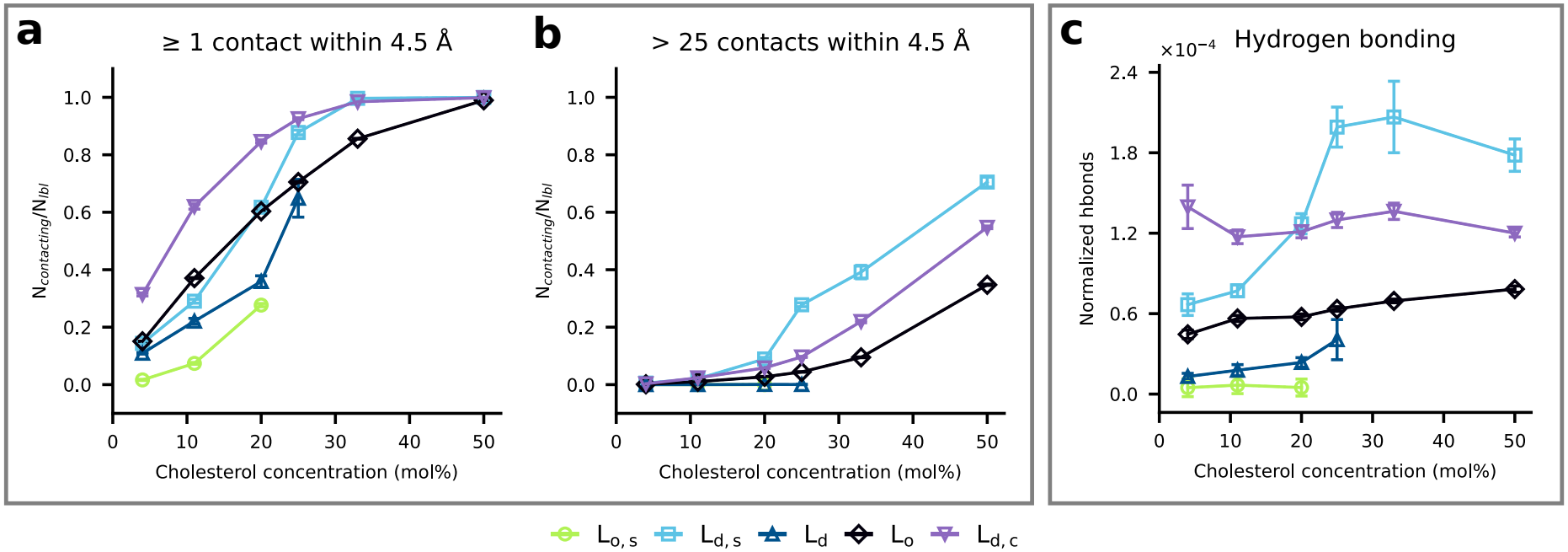
The *L*_d,c_ motif has the highest fraction of lipids in contact with cholesterol in the rippled membranes, while *L*_d,s_ has the highest fraction of lipids in extensive contact at high cholesterol concentrations. Data are shown only when at least 10 lipids of a motif are present in the system (Table S3). In panels a), b), and c) the reported values and standard deviations have been obtained from the block averages of five 10 ns blocks. The first two panels show the average fraction of each lipid motif forming contacts between the heavy atoms of lipid tails and cholesterol on the same membrane leaflet as a function of cholesterol concentration, considering a) all contacts, and b) only extensive contacts with more than 25 atoms. The cutoff for two atoms to be in contact is 4.5 Å. c) Average number of hydrogen bonds between the phospholipids and cholesterol over the final 50 ns. The average counts have been divided by the number of phospholipids assigned to each motif, combining DMPG and DMPC, and by the number of cholesterol molecules in the system.

The hydrogen-bonding results in Fig. 7c qualitatively mirror the contact-based analysis: *L*_d,c_ lipids show the highest normalized hydrogen-bonding levels at low cholesterol concentrations, whereas *L*_d,s_ lipids show the highest normalized levels in cholesterol-rich membranes. Moreover, the *L*_d,c_ and *L*_d,s_ hydrogen-bonding curves cross near 20 mol%, the highest cholesterol content among the rippled systems. This crossover accompanies a redistribution of the *L*_d,s_ population: high-splay configurations located in thin regions, where cholesterol is depleted, become less prominent, whereas moderately splayed configurations remain represented in the planar bilayers (Figs. S7 and S10).

#### 3.3.2 Site-specific hydrogen bonding and phospholipid positions around cholesterol

To further understand the relationship between lipid-cholesterol interactions and lipid hydrocarbon chain conformations in high-cholesterol environments, we quantified how individual atoms or atom groups contribute to hydrogen bonding and the two-dimensional spatial distribution of lipid motifs around the cholesterol molecules. We selected the membrane containing 33 mol% cholesterol for a more detailed analysis because it exhibited pronounced differences between the phospholipid motifs in both lipid-cholesterol contacts and hydrogen bonding (Fig. 7).

Figure 8a presents the normalized number of hydrogen bonds formed by oxygen atoms or hydroxyl groups, shown separately for DMPG and DMPC. The site-resolved data for 33 mol% cholesterol show which acceptor groups account for the higher normalized hydrogen bonding of *L*_d,s_ lipids. For the case of *L*_o_ and *L*_d,c_ lipids, the *sn*-2 tail carbonyl oxygen consistently forms the greatest number of hydrogen bonds across all studied concentrations (Fig. S11). Unlike *L*_o_ and *L*_d,c_ lipids, the hydrogen bonding pattern of *L*_d,s_ lipids, however, depends on concentration (Figs. 7c and S11). Notably, for *L*_d,s_ the *sn*-1 carbonyl oxygen also contributes substantially from about 20 mol% cholesterol upward, whereas between 4 and 20 mol% the *sn*-2 carbonyl oxygen forms the most hydrogen bonds, similar to *L*_o_ and *L*_d,c_. Altogether, the results suggest that the increased spacing between *L*_d,s_ tails provides a more favorable or flexible spatial arrangement for cholesterol-phospholipid interactions within the tail region.

**Figure 8:**
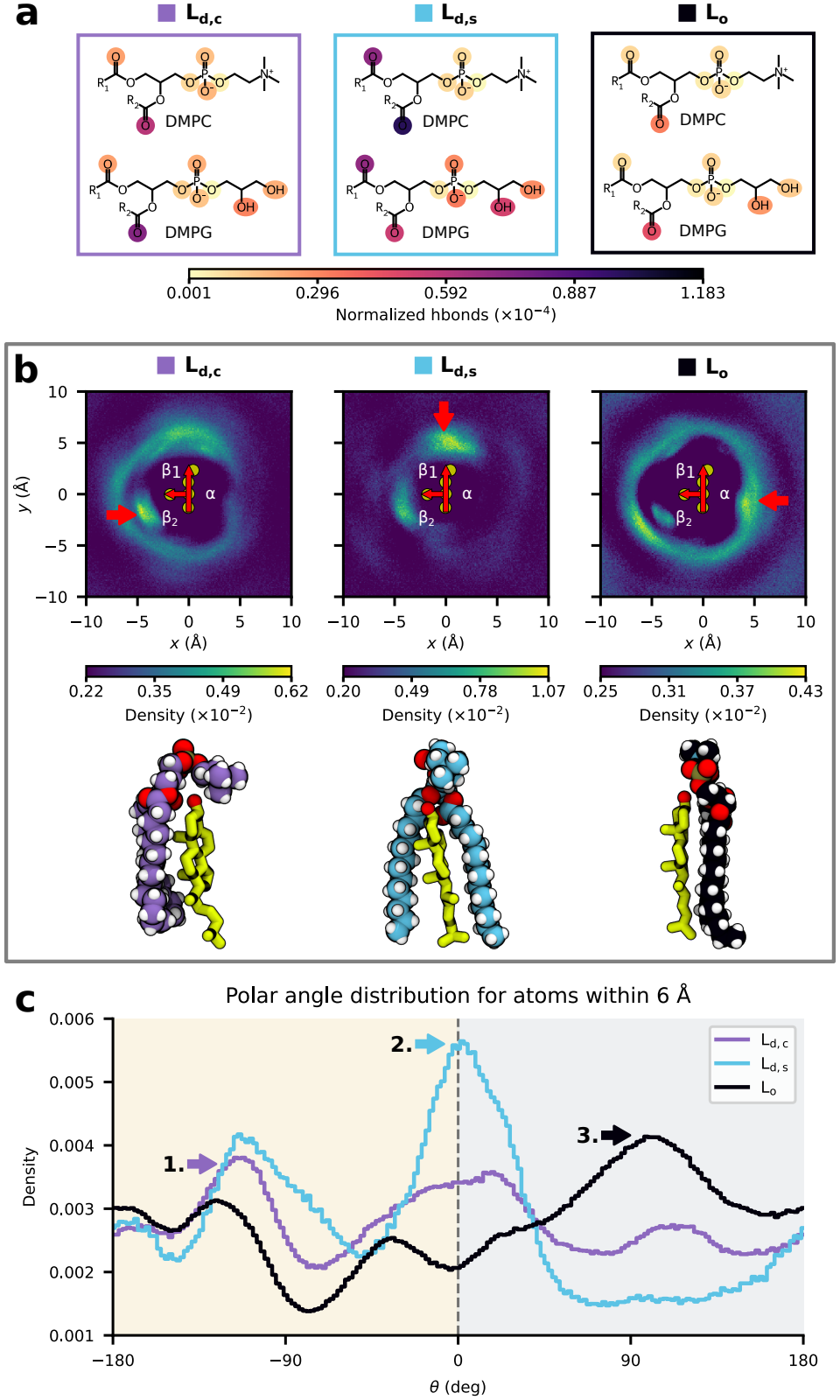
Lipid motifs interact with cholesterol in distinctive ways at 33 mol% cholesterol. a) Average number of hydrogen bonds with cholesterol formed by different phospholipid oxygen atoms or hydroxyl groups plotted on to the molecular structure of the lipid headgroup region. The *sn*-1 and *sn*-2 tails have been denoted as *R*_1_ and *R*_2_, respectively. The average values have been normalized by the numbers of lipid motifs for each phospholipid type (DMPG and DMPC separately) and the number of cholesterol molecules. b) Pooled two-dimensional spatial distribution of phospholipid glycerol C2 atoms around cholesterol molecules, with the cholesterol C13 atom at the center. Yellow circles indicate the average positions of two atoms colored similarly in Fig. S3. The rough and smooth faces of cholesterol are denoted as *β* and *α*, respectively, as in Ref. [32]. The labels *β*_1_ and *β*_2_ mark the two sectors of the rough side on either side of the methyl groups. The distributions visualized are between the 30th and 100th percentile of the data. Snapshots below each distribution illustrate representative phospholipid-cholesterol configurations corresponding to the highest density regions with each lipid motif. c) Polar angle distributions of phospholipid C2 atom positions within 6 Å from the cholesterol C13 atoms. The cholesterol faces are indicated by shaded regions (rough *β* face = yellow, smooth *α* face = gray). The angle corresponding to the B,D edge of the cholesterol ring system (see Fig. S3) is denoted by a dashed line.

At 33 mol% cholesterol, the angular distributions of phospholipid C2 atoms around cholesterol, computed separately for each motif, show distinct but overlapping features (Fig. 8b,c). In the reference frame used here, the smooth *α* face lies near *θ* = +90*^◦^* and the B,D edge of the sterol ring system near *θ* = 0*^◦^*. The rough *β* side lies near *θ* = *−*90*^◦^*, where the methyl groups separate the *β*_1_ sector (*−*90*^◦^ < θ <* 0*^◦^*) from the *β*_2_ sector (*−*180*^◦^ < θ < −*90*^◦^*) (Figs. 8b and S3). *L*_o_ has its principal maximum on the smooth-face side and a secondary maximum in the *β*_2_ sector, with a pronounced minimum near the methyl-directed region. *L*_d,s_ has its strongest maximum near the B,D edge and a secondary maximum in the *β*_2_ sector. *L*_d,c_ has the broadest and least anisotropic distribution, with its highest density in the *β*_2_ sector and a nearly equal population around the B,D edge. A maximum in the *β*_2_ sector is thus common to all three motifs and is not specific to *L*_d,c_. Between its maximum and minimum defined as the 30th and 100th percentile of the data, the density varies by a factor of about 2 for *L*_o_, 5 for *L*_d,s_, and 3 for *L*_d,c_. Relative to a uniform angular distribution, the smooth-face maximum of *L*_o_ is about 1.5 times higher and the B,D edge maximum of *L*_d,s_ about 2 times higher, whereas the *L*_d,s_ density at the smooth face is close to half the uniform value. Because *L*_o_ makes up about 72% of the phospholipids and *L*_d,s_ about 4%, *L*_o_ lipids remain the most common lipids at every position around the sterol, including the B,D edge. These distributions show an association between the assigned conformational motifs and the positions of the phospholipid C2 atoms relative to the sterol. They do not establish exclusive occupation of particular sterol faces.

The preferential localization of *L*_d,s_ lipids to the B,D edge of the sterol ring system and to the *β*_2_ sector offers a possible structural explanation for the increased cholesterol contacts and hydrogen bonding observed for this motif at high cholesterol concentrations. The observed spatial arrangement is consistent with cholesterol partially occupying the space between the separated *sn*-1 and *sn*-2 tails (see Snapshot 2 in Fig. 8b), possibly allowing the cholesterol molecules to interact more freely with either of the tails. While cholesterol is known to influence tail order of saturated phospholipids in a manner that depends on the sterol face interacting with the lipid [4, 29–31], our results suggest that cholesterol may also be associated with lipid tail splaying, potentially through interactions at the edge of the sterol ring system.

Although Fig. 8c presents results only for the 33 mol% system, the smooth-side maximum of *L*_o_ and the edge-associated maximum of *L*_d,s_ are present at all cholesterol concentrations from 11 to 50 mol% (Fig. S12). The relative heights of the *L*_d,c_ maxima vary with concentration. The association between conformational motif and sterol-relative position is therefore not specific to the 33 mol% system, although the dominant position of *L*_d,c_ is not conserved. We also compared the projected distributions of phospholipid headgroup reference atoms (N of DMPC and OC3 of DMPG) around cholesterol at 33 mol% (Fig. S13), and no clear motif-specific differences were apparent. These distributions do not directly quantify cholesterol solvent exposure or headgroup shielding.

## 4 Discussion

We examined how cholesterol changes the morphology and the phospholipid chain conformations of 1:9 DMPG:DMPC bilayers at 297 K. The central result is that cholesterol removes the thin regions of the ripple-like bilayer and that the conformational differences that remain among lipids track their position at the sterol. It rests on the five following findings: First, the area of thin regions decreases gradually with cholesterol content, and no thin regions remain at 33 and 50 mol%. Second, cholesterol is depleted from thin regions in the rippled systems. Third, in addition to the four motifs described for DPPC [41], the classification yields a fifth motif, the constrained disordered *L*_d,c_, and two subtypes of the splayed disordered motif *L*_d,s_, a high-splay Type 1 and a moderately splayed Type 2. Fourth, the motifs found in and around thin regions (*L*_o,s_, Type 1 of *L*_d,s_, and *L*_d_) decline, whereas *L*_d,c_ becomes more abundant up to 20 mol% and has the highest cholesterol contact fraction in the rippled systems. Fifth, the planar bilayers at 33 and 50 mol% still contain three motifs, *L*_o_, *L*_d,c_ and Type 2 of *L*_d,s_. Sixth, two of these motifs occupy characteristic positions around the sterol at all concentrations from 11 to 50 mol%: *L*_o_ at the smooth *α* face and *L*_d,s_ at the B,D edge, which lies between the *α* face and the *β*_1_ sector of the rough side (Figs. 8b,c and S3). At 33 mol%, a further maximum in the *β*_2_ sector is common to all three motifs. DMPG and DMPC follow the same trends.

The pattern of thin and thick regions in the cholesterol-free system resembles the ripple-like structures reported in earlier simulations of DMPC [39, 85, 86] and DPPC [41, 42, 87, 88], including the lack of clear uniaxial order [39, 42]. Simulated ripple structures depend on the size of the unit cell [37, 39, 42], and the pattern found here may be a precursor of a more uniform structure. Although the simulations are long and the systems large in MD terms, they do not show whether it would evolve further on longer time scales. We therefore regard it as ripple-like or as a metastable precursor, consistent with other studies [42, 87, 88], and not as the fully developed asymmetric *P_β′_* phase. We did not determine the depth or prevalence of chain interdigitation, which several simulation studies report for the thin parts of ripple structures [37–39, 41, 45, 88] and which X-ray data on the DMPC ripple phase argue against [14], and we therefore describe the regions only by their thickness. We also note that 297 K lies in the experimental main transition region of DMPC/DMPG mixtures (*≈* 23–25 *^◦^*C [48]). The main-transition temperature of the present mixture with the CHARMM36 model was not determined. For single-component DMPC and DPPC bilayers the model has been reported to reproduce it [39]. Because the cholesterol-free system ordered spontaneously after cooling from the fluid phase, 297 K lies at or below the main transition of the model for this system size.

The cholesterol range in which the thin regions are lost can be compared with earlier work. Experiments on saturated phosphatidylcholines place the disappearance of the *P_β′_* phase at approximately 15 to 20 mol% cholesterol and show that the ripple structure changes gradually rather than abruptly [12, 19–21]. In the mesoscopic phase diagram of de Meyer and Smit, cholesterol converts the ripple phase into the liquid-ordered phase between the pre- and main transitions, and at 30 *^◦^*C bilayer properties change strongly up to about 30 mol% cholesterol and only slightly beyond [43]. A coarse-grained DMPC/cholesterol model gave a gradual loss of the ripple near 20 mol% and a slight preference of cholesterol for thicker domains [44]. In the present systems the change is also gradual, and cholesterol is likewise depleted from thin regions. Thin regions still cover 15% of the area at 20 mol% and 2% at 25 mol%, and none remain at 33 mol%, which is a somewhat higher cholesterol content than in the experiments. A similar range was reported for all-atom simulations of much smaller DPPC systems at 30 *^◦^*C, in which the ripple weakened between 20 and 25 mol% cholesterol and the bilayer was lamellar at 30 mol% [45]. The present systems contain 4096 lipids and were simulated for 5.15 *µ*s each. Even so, the surface undulations still vary slowly at the end of the trajectories, and the thin regions that remain at 20 and 25 mol% may disappear on longer time scales. Significantly longer simulations of systems of this size are, however, currently not feasible.

The conformational analysis reproduces, for a mixed DMPG/DMPC bilayer, the four motifs first described for the DPPC ripple phase [41]. In the rippled systems the motifs are arranged relative to the thin regions as reported for DPPC [41]: *L*_o,s_ and Type 1 of *L*_d,s_ are concentrated in thin regions, and disordered *L*_d_ lipids tend to line their boundaries. Similar disordered zones adjacent to thinner ripple regions and ripple kinks have been reported in previous atomistic simulations performed near or below chain-melting temperatures [37, 39, 41, 88]. In particular, Khakbaz and Klauda [39] identified a transition region with substantial chain splay and disorder between the thicker and thinner regions of simulated DMPC ripples. The present analysis resolves related conformational heterogeneity into physically characterized motifs and follows their populations and cholesterol associations across the concentration series. Lines of disordered lipids at the boundaries of thin regions are in line with the model of Heimburg [9], which attributes ripple formation to localized chain melting that organizes into line defects. Other theoretical and computational studies emphasize the contributions of hydration, tilt, and local chain packing to membrane rippling [13, 37, 38, 42, 89–92]. The present data do not discriminate between these views.

Two new elements of the classification go beyond the earlier study of DPPC [41]. The first is the fifth motif, *L*_d,c_, which combines an intermediate fraction of gauche dihedrals with restricted splay (Fig. 3c). It is present in the bi-component DMPC/DMPG systems without cholesterol, but it was not reported in the single component DPPC systems [41]. Its fraction rises most steeply at the lowest cholesterol content, where most of the thin area is still present, and stays at 23–25% from 20 mol% upward. It has the highest cholesterol contact fraction at 4, 11 and 20 mol%. The motif is found within thick regions and, in part, next to the *L*_d_ lines, and it remains abundant in the planar bilayers, where *L*_d_ is essentially absent. Its occurrence is therefore not tied to boundaries between ordered and disordered lipids. One possible interpretation of the motif redistribution is that partially disordered, weakly splayed conformations such as *L*_d,c_ help to accommodate local packing mismatch near cholesterol. This would be in line with models in which flat acyl chain packing is favored in the vicinity of cholesterol [93], in which cholesterol locally stabilizes the liquid-ordered state relative to solid or liquid-disordered states via nearest-neighbor interactions [94], and in which cholesterol suppresses the *P*_*β*′_ phase by altering the distribution of free volume in the membrane [21]. Packing frustration and the associated free-energy changes were not quantified, so this remains an interpretation.

The second new element is the division of the splayed disordered motif *L*_d,s_ into two subtypes, which were distinguished by their splay angle after clustering. Type 1 forms a distinct high-splay population (operationally, time-averaged *ψ >* 50*^◦^*), is concentrated in thin regions, and is confined to the systems that contain thin regions. Type 2 is moderately splayed (*ψ <* 50*^◦^*) and persists in the planar bilayers at 33 and 50 mol%, where it accounts for about 4 to 5% of the phospholipids. Splayed conformations were described before in and next to the thin parts of simulated ripples [39, 41]. A splayed conformation that persists in planar, cholesterol-rich bilayers has, to our knowledge, not been reported. In these bilayers all *L*_d,s_ lipids are of Type 2, so that the extensive cholesterol contacts and the position at the B,D edge discussed below are properties of this subtype.

Ripple studies of DMPC/cholesterol have been interpreted with models in which cholesterol-free ordered DMPC alternates with stripes containing about 20 mol% cholesterol, placed either as flat strips between ripple ridges [19, 22] or at the distorted peaks and valleys of the ripple [12]. These models were inferred from ripple periodicities and are not measurements of local composition. The present depletion of cholesterol from thin regions, and the low cholesterol contact of the *L*_d_ lipids that line them, are compatible in direction with the flat-strip picture, although cholesterol is depleted from the thin regions rather than excluded.

The location of cholesterol can be compared with two earlier atomistic studies. In binary DPPC/cholesterol bilayers, ordered and cholesterol-rich nanodomains formed in an otherwise disordered and cholesterol-poor membrane [35]. Within the nanodomains, cholesterol was located in the liquid-ordered-like region around a hexagonally packed core, which was the thickest and most ordered part of the domain and was free of cholesterol. A similar arrangement, with tightly packed saturated chains separated by interstitial regions enriched in cholesterol, was found in the liquid-ordered phase of a ternary DOPC/DPPC/cholesterol bilayer [5]. The present results agree with Ref. [35] in two respects. Cholesterol is found mainly in the thicker regions (Fig. 1d), and the disordered *L*_d_ lipids that line the thin regions have lower cholesterol contact fractions than *L*_o_ and *L*_d,c_ lipids; we note that Javanainen et al. did not classify lipid motifs, they only identified the ordered and disordered phases of the membranes. These studies differ from the present one in composition, in system size (348 lipids in Ref. [5] and about 1000 lipids in Ref. [35], compared with 4096 here), in simulation length (up to 1.3 *µ*s in Ref. [35]), and in part in the force field (Slipids in Ref. [35], CHARMM36 in Ref. [5] and here), so that the agreement does not rest on one model or one system size. Dutta and Manna [45] reported the opposite for rippled DPPC/cholesterol bilayers, an enrichment of cholesterol in the ripple valleys and in disordered dislocation lines. Their systems contained 256 lipids, and system size has been found to be crucial for ripple formation [41, 42]. They also differ from ours in chain length, in headgroup composition, and in temperature relative to the main transition (their DPPC bilayers were simulated at 30 *^◦^*C, about 11 K below the experimental main transition of DPPC [11], whereas 297 K is close to that of DMPC). Which of these differences accounts for the opposite result is not clear.

In the planar bilayers at 33 and 50 mol%, the three remaining motifs are more spatially interspersed than in the rippled systems. Structural heterogeneity of cholesterol-rich bilayers has been reported before, as small cholesterol clusters in a coarse-grained model of a DMPC/cholesterol membrane [43, 44] and as highly ordered domains within the liquid-ordered phase of DPPC/cholesterol mixtures [36]. The present result adds a description at the level of the chain conformations of individual phospholipids and relates it to the position of each phospholipid at the sterol. The preference of the ordered *L*_o_ motif for the smooth *α* face agrees with previous studies, in which the *α* face was associated with increased lipid packing and the rough *β* side with disrupted packing [4, 29–31]. For domain boundaries, a preference of the smooth face for the liquid-ordered side was reported in a ternary mixture [5], whereas no orientational preference was found in binary DPPC/cholesterol bilayers [35]. Those studies concern the orientation of cholesterol at domain boundaries and not the conformations of individual phospholipids. The splayed *L*_d,s_ motif is associated with the B,D edge of the ring system, between the *α* face and the *β*_1_ sector of the rough side. From 25 mol% cholesterol upward it also has the highest fraction of extensive tail contacts and the highest normalized hydrogen bonding, with both carbonyl oxygens involved. The *L*_d,c_ motif has the least anisotropic distribution. At 33 mol% its highest density lies in the *β*_2_ sector, with a nearly equal population around the B,D edge, but the relative heights of its maxima vary with concentration, and we therefore do not assign it to one sterol face. All three distributions overlap. They show association, not exclusive occupation, and they do not establish whether the position at the sterol shapes the chain conformation or the reverse.

There are some limits that apply to the above conclusions. The analysis assigns one conformational-ensemble label to each lipid over a single 50 ns window, so motif residence times and interconversion kinetics were not determined. Clustering shorter windows jointly was precluded by the memory cost of the similarity matrix. The motif populations were compared among separate simulations, which does not establish individual motif-conversion pathways. Previous work indicates that multiple cholesterol molecules can cooperate in lipid ordering [32], and their separate and collective contributions were not isolated here.

The motifs are characterized by chain order and tail splay, and chain order is accessible to experiment as an ensemble average. Based on that, we speculate that the following experimental tests might be possible. First, the fraction of *gauche* conformers at selected chain positions can be measured by infrared spectroscopy of specifically chain-deuterated phospholipids [81], a method that has been applied to phosphatidylcholine/cholesterol bilayers [95]; infrared spectroscopy has also been applied to DMPC/DMPG mixtures [48]. Such measurements would test the population-weighted, position-resolved *gauche* fractions predicted by the simulations and their change with cholesterol content; they would not resolve individual motifs. Second, deuterium NMR of chain-deuterated DMPC or DMPG could test ensemble chain-order signatures, separately for the two phospholipids. Spectrally distinguishable populations in sufficiently slow exchange could additionally constrain exchange dynamics [27], but an unresolved spectrum would neither exclude the reported conformational heterogeneity nor establish motif-specific lifetimes. Third, the splay angle, together with the extension of each chain, determines the distance between the two chain termini of a molecule, which differs between the two subtypes of *L*_d,s_. To our knowledge there is no established probe of this quantity, and lipids labeled at both chain ends would be needed. Fourth, comparison with 18,19-dinorcholesterol would probe the dependence of sterol-associated chain organization on the ring methyl groups. Previous simulations found a reversal, rather than an elimination, of face-dependent packing, from *α*-face preference for cholesterol to *β*-face preference for the demethylated sterol [30], and experimental comparisons indicate a slightly weaker condensing action of the analogue [33]. Because removing the methyl groups also changes sterol tilt and the ordering and condensing of the bilayer [30, 31], such a comparison would test sensitivity to sterol structure rather than the face assignment itself. Ensemble methods average over all motifs, so each test would have to be compared with the population-weighted prediction from the simulations.

The composition studied here follows a liposomal DMPC/DMPG/cholesterol formulation [53], and the formulation relevance of this study lies in its characterization of how cholesterol changes membrane morphology and phospholipid conformational organization in such a mixed saturated membrane. A structural prediction for future studies is that the disappearance of ripple-like morphology need not eliminate heterogeneity in chain order and tail splay. Whether this residual heterogeneity influences permeability, peptide insertion, membrane remodeling, or other formulation properties remains to be established. Possible contexts for such tests include permeability at order–disorder boundaries [96] and peptide-driven remodeling of DMPC liposomes into nanodiscs [97, 98].

## 5 Conclusions

Large-scale atomistic MD simulations combined with unsupervised conformational clustering show that, at 297 K and near the experimental main transition of the cholesterol-free mixture, cholesterol changes 1:9 DMPG:DMPC bilayers by removing their thin regions and not by changing their mean chain order. The phospholipids of the resulting planar bilayers still differ in chain conformation, and two of the three conformational motifs have preferred positions around the sterol: ordered lipids are found more often at its smooth face and splayed lipids at one edge of its ring system. The ripple-like pattern of thin and thick regions fades gradually with cholesterol content. Thin regions cover more than half of the cholesterol-free bilayer, shrink to 2% of the area at 25 mol%, and are absent at 33 and 50 mol%. In the rippled systems, cholesterol is depleted from the thin regions.

The ratios of the chain conformations change together with the morphology, and two elements of their classification are new. In addition to the four motifs described earlier for DPPC, the clustering yields a fifth, the constrained disordered *L*_d,c_. The splayed disordered motif *L*_d,s_ comprises two subtypes that differ in splay angle, a high-splay Type 1 and a moderately splayed Type 2. As cholesterol is added, the motifs located in and around thin regions (*L*_o,s_, Type 1 of *L*_d,s_, and *L*_d_) decline. In contrast, *L*_d,c_ rises from 8% of the phospholipids without cholesterol to 23–25% from 20 mol% upward and has the highest cholesterol contact fraction in the rippled systems.

The planar bilayers at 33 and 50 mol% are not conformationally uniform in their time averaged chain conformations. They retain *L*_o_, *L*_d,c_ and Type 2 of *L*_d,s_, and these motifs relate differently to the sterol. From 11 to 50 mol%, *L*_o_ lipids are found preferentially at the smooth *α* face of cholesterol and *L*_d,s_ lipids at the B,D edge of its ring system, whereas *L*_d,c_ shows no conserved preference. From 25 mol% upward, *L*_d,s_ also has the highest fraction of extensive contacts and the highest normalized hydrogen bonding with cholesterol.

These results relate the position of a phospholipid at the sterol to its chain conformation. They predict that a bilayer of this composition can lose its ripple-like morphology and remain heterogeneous in chain order and tail splay. Infrared spectroscopy of chain-deuterated lipids could test the predicted population-averaged chain order, and deuterium NMR could reveal coexisting populations if these exchange slowly on its time scale.

## Acknowledgments

S.H. and A.B. thank the University of Helsinki Doctoral Programme in Drug Research (DPDR), the Orion Research Foundation sr (grant 250021) and the Vilho, Yrjö and Kalle Väisälä Fund (grant 240029), and M.K. thanks Foundation PS and Research Council of Finland Flagship of Advanced Mathematics for Sensing Imaging and Modeling (grant 358944) and Research Council of Finland project Green by Design: A Biomimetic and AI-Driven Strategy for Next-Generation Biopesticides (grant 375676) for financial support. A.K. was supported by The Academy of Finland (grant 350636) and A.B. was also supported by the Academy of Finland (grant 376618). We thank CSC – IT Center for Science, Finland, for generous computational resources (project 2004425) and for awarding this project access to the LUMI supercomputer, owned by the EuroHPC Joint Undertaking, hosted by CSC (Finland) and the LUMI consortium through Finnish LUMI Extreme Scale Access (project 462000354).

## Conflicts of interest

None to declare.

## Data availability

Data, parameters and movies are openly available at https://github.com/SoftSimu/mixed-bilayers.

## Author Contributions

All authors participated in project design, provided critical feedback on data acquisition, analysis, interpretation of the result, and manuscript revisions. S.H. performed the computer simulations, and S.H. and M.D. did the data analysis. S.H. wrote the first draft of the manuscript.

## Supplementary material

Tables S1 and S2 contain additional information on the simulation parameters used in the energy minimization, equilibration and production runs. Table S3 lists the number of lipid motifs identified at each cholesterol concentration. Table S4 lists the gauche percentages for each lipid motif.

Figure S1 shows the equilibration of the systems through the assessment of the unit box area and the standard deviation of phospholipid C2 heights (*σ_z_*). Figure S2 contains annotated molecular structures of the simulated lipids. Figure S3 contains cholesterol structure with annotated atoms relevant to the analysis of the two-dimensional atom distribution. Figure S4 shows the time-averaged numbers of atom contacts between the upper and lower leaflets. Figure S5 shows local height offset (Δ*z*) and thickness of the membrane at the *xy*-position of cholesterol O3 atoms. Figure S6 presents the frequency of gauche angles at each tail dihedral position. Figure S7 contains the splay angle *vs* tail order scatter plots at each cholesterol concentration separately. Figure S8 shows local thickness of the membrane at the *xy*-position of each lipid motif C2 atom. Figure S9 shows the fraction of lipid motifs positions associated with thick regions and their enrichment to thick regions. Figure S10 contains the *xy*-positions of L_d,s_ lipids colored based on their splay angle. Figure S11 shows the normalized number of hydrogen bonds per atom or atom group for each lipid motif across a 4– 50 mol% concentration range. Figure S12 shows the distributions of the polar angles between the phospholipid C2 and cholesterol C13 atoms calculated based on the two-dimensional distribution maps at concentrations ranging from 4 to 50 mol%. Figure S13 contains the two-dimensional distribution of phospholipid headgroup atoms around cholesterol molecules.

Three supplementary movies (Movie 1, Movie 2, and Movie 3) show the representative high-density phospholipid-cholesterol configurations for *L*_d,s_ (Type 2), *L*_o_, and *L*_d,c_, respectively. These configurations correspond to the angular distribution maximums of the phospholipid C2 atom around cholesterol for each motif. All movies are taken from the 33 mol% cholesterol system and show a singular phospholipid-cholesterol pair as an example.

## Supplementary InFormation

### Energy minimization and equilibration

Energy minimization was performed using the Steepest descent algorithm without constraining any bonds to resolve any bad contacts, and subsequently with bonds connecting to hydrogen atoms constrained until the maximum force was 1000 kJ mol^-1^ nm^-1^ (Table S1). The first 2 ns equilibration simulation was carried out with 1000 kJ mol^-1^ nm^-2^ position restraints on the lipid phosphorus or the cholesterol oxygen atoms using a time step of 1 fs to prevent leaflet separation, followed by 20 ns of equilibration with a time step of 2 fs without position restraints (Table S2). Both of these equilibration runs were carried out at 325 K and 1 bar under isothermal-isobaric (NpT) conditions, using the Berendsen barostat [1] with semi-isotropic pressure coupling of 1 bar along *xy* and *z* directions and the v-rescale thermostat [2] with a time constant of 0.1 ps and the lipids and solvent coupled separately. After the second part of the equilibration scheme, the barostat was changed to Parrinello-Rahman [3] and the simulation temperature was lowered to 297 K but other simulation parameters were kept similar. During all of the equilibration steps, the center of mass translational velocity was removed from the membrane and water separately and the equations of motion were integrated using the leap-frog algorithm.

**Table S1:** Key parameters for the energy minimizations carried out for the systems.

|  | Energy minimization #1 | Energy minimization #2 |
|---|---|---|
| Force tolerance ( kJ/mol/nm<sup>1</sup>) | 1000 | 1000 |
| Constraints | none | h-bonds |

**Table S2:** Simulation parameters during equilibration stage and the production run. The table uses GROMACS naming convention for the molecular dynamics parameters; dt=timestep, comm-grps=groups used for center of mass motion removal, tc_grps = temperature coupling groups, Tcoupl = thermostat, tau_t = temperature coupling constant, ref_t = target simulation temperature, nsttcouple = step interval for temperature coupling, Pcoupls = barostat, tau_p = pressure coupling constant, pcoupletype = pressure coupling type, nstpcouple = step interval for pressure coupling. Note that multiple parameters related to temperature coupling have been left empty for production run since Langevin dynamics has been applied.

|  | Equilibration #1 | Equilibration #2 | Equilibration #3 | Production run |
|---|---|---|---|---|
| length (ns) | 2 | 20 | 5100 | 50 |
| dt (ps) | 0.001 | 0.002 | 0.002 | 0.002 |
| comm-grps | MEMB SOLV | MEMB SOLV | MEMB SOLV | System |
| tc_grps | MEMB SOLV | MEMB SOLV | MEMB SOLV | - |
| Tcoupl | v-rescale | v-rescale | v-rescale | - |
| tau_t | 0.1 0.1 | 0.1 0.1 | 0.1 0.1 | - |
| ref_t | 325 325 | 325 325 | 297 297 | 297 |
| nsttcouple | 20 | 20 | 20 | 20 |
| Pcoupl | berendsen | berendsen | Parrinello-Rahman | Parrinello-Rahman |
| tau_p | 5.0 | 5.0 | 5.0 | 5.0 |
| pcoupltype | semiisotropic | semiisotropic | semiisotropic | semiisotropic |
| ref_p | 1 1 | 1 1 | 1 1 | 1 1 |
| compressibility | 4.5e-5 4.5e-5 | 4.5e-5 4.5e-5 | 4.5e-5 4.5e-5 | 4.5e-5 4.5e-5 |
| nstpcouple | 20 | 20 | 20 | 20 |

**Figure S1:**
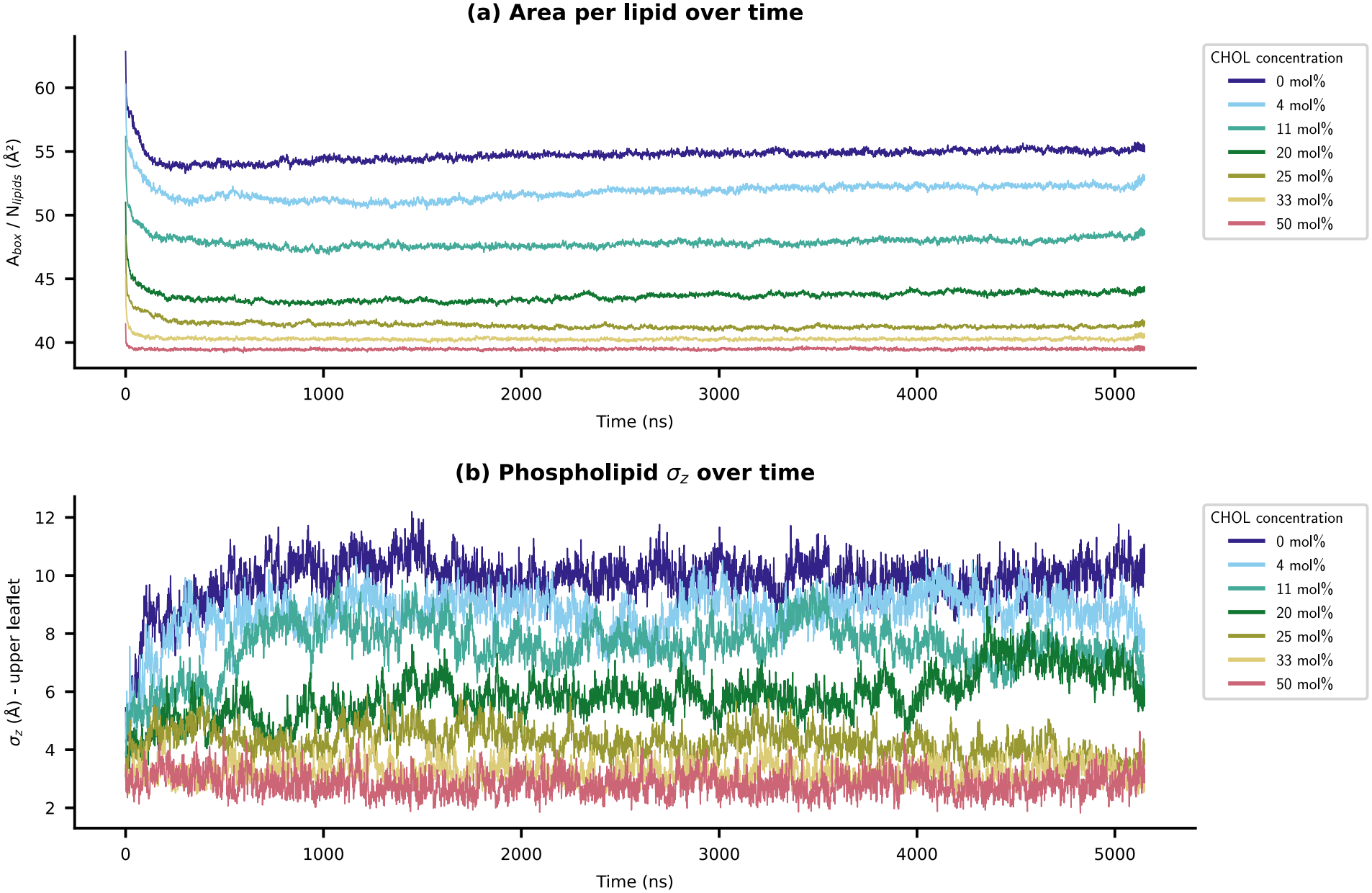
Estimating equilibration through the quantification of (a) box area divided by number of lipids on one leaflet and (b) standard deviation of the phospholipid C2 atom positions in the *z* direction (*σ_z_*) in the upper leaflet over time for each of the membranes with different cholesterol (CHOL) concentrations. The former is a simplified way of calculating area per lipid, whereas the latter can be used to quantify surface undulations in the system. Each of the two measurables was quantified during equilibration #3 and the production run (i.e., simulations at the target temperature of 297 K).

## Molecular structures

**Figure S2:**
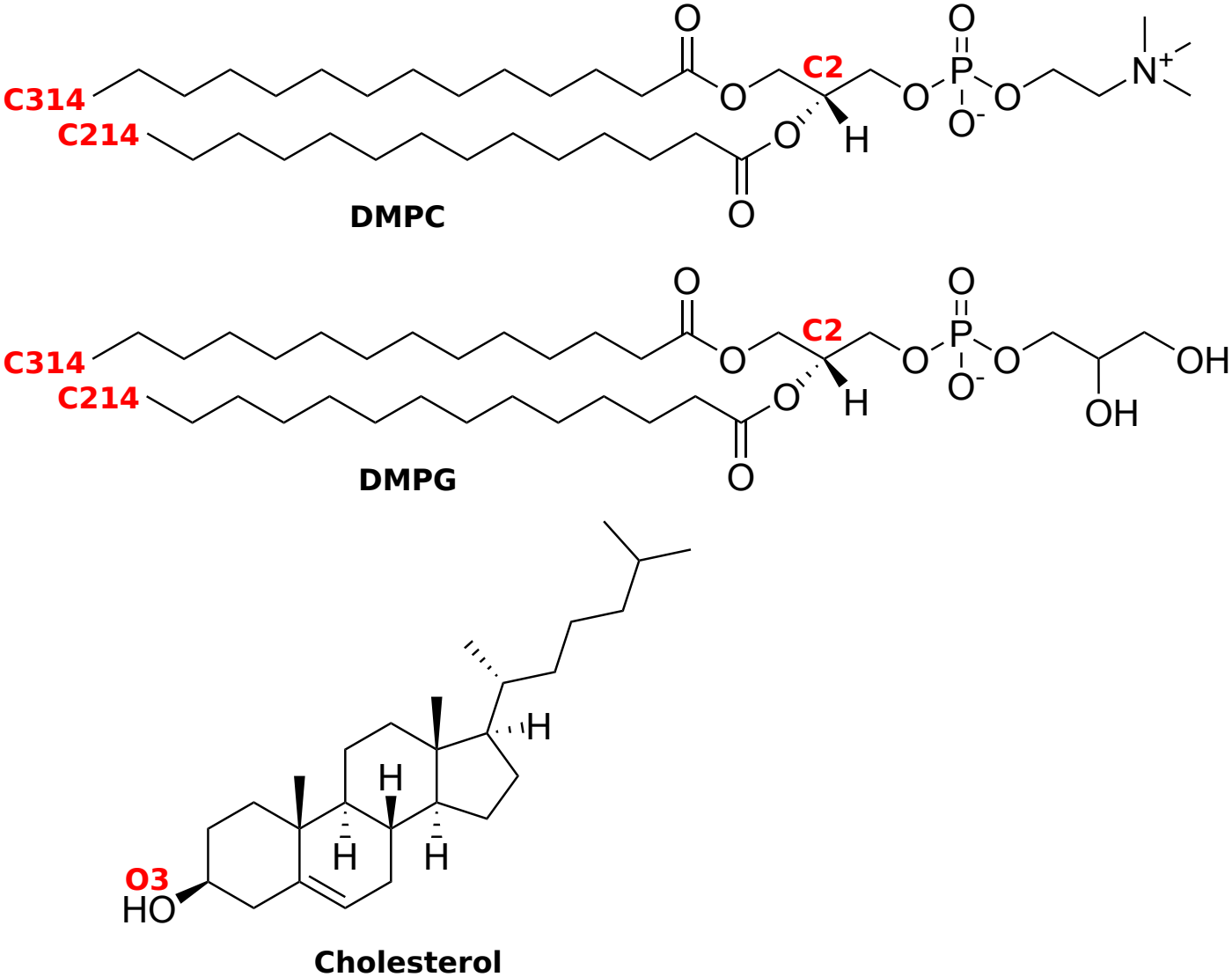
Molecular structures of the lipids modeled in this study: DMPC, DMPG and cholesterol. The phospholipid and cholesterol atoms relevant for understanding the surface and the splay angle analyses have been annotated. The C214 and C314 atoms are referred as “terminal carbon atoms” and the C2 atom as “central carbon atom” in the main text.

**Figure S3:**
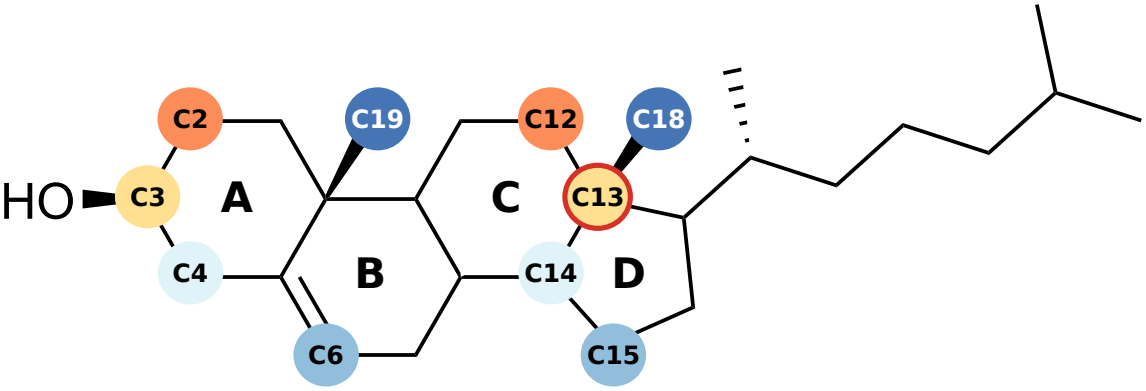
Molecular structure of cholesterol with atoms relevant to the two-dimensional atom distribution analysis highlighted and annotated. The C13 atom, which was used to center the molecule at the origin, is highlighted in red. In addition, the C2-C4 and C12-C14 atoms were utilized to align the molecule along the *y*-axis, whereas the C13-C3 vector was aligned with the *z*-axis. The average atomic *xy*-positions of the atoms highlighted with identical colors are plotted as yellow circles in the distribution plots shown in Fig. 8b of the main text.

## Supplementary results

**Figure S4:**
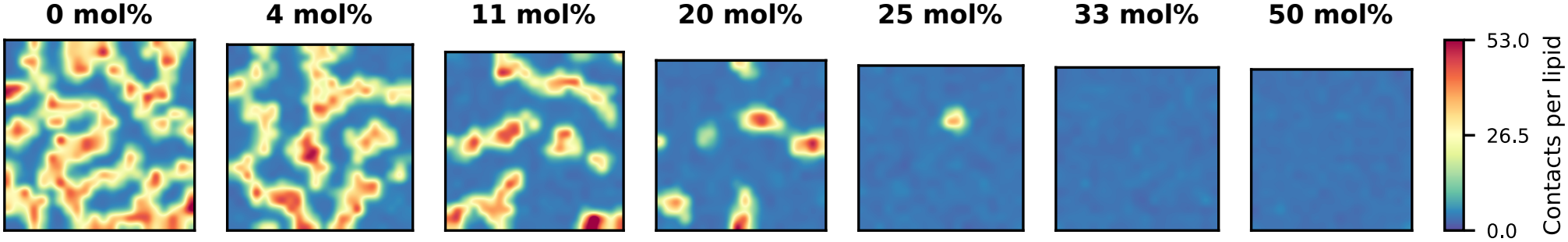
Time-averaged number of atom contacts within 4.5 Å between upper and lower leaflet lipids. Phospholipid tails and cholesterol heavy atoms were included in the analysis. The per-lipid contact counts on the upper leaflet were interpolated onto a regular 2D grid, with the number of grid cells in one dimension chosen as the average box length in the *x*-dimension divided by 15 Å (rounded to the nearest integer). The upper limit of the color map corresponds to the 99th percentile of the data.

**Figure S5:**
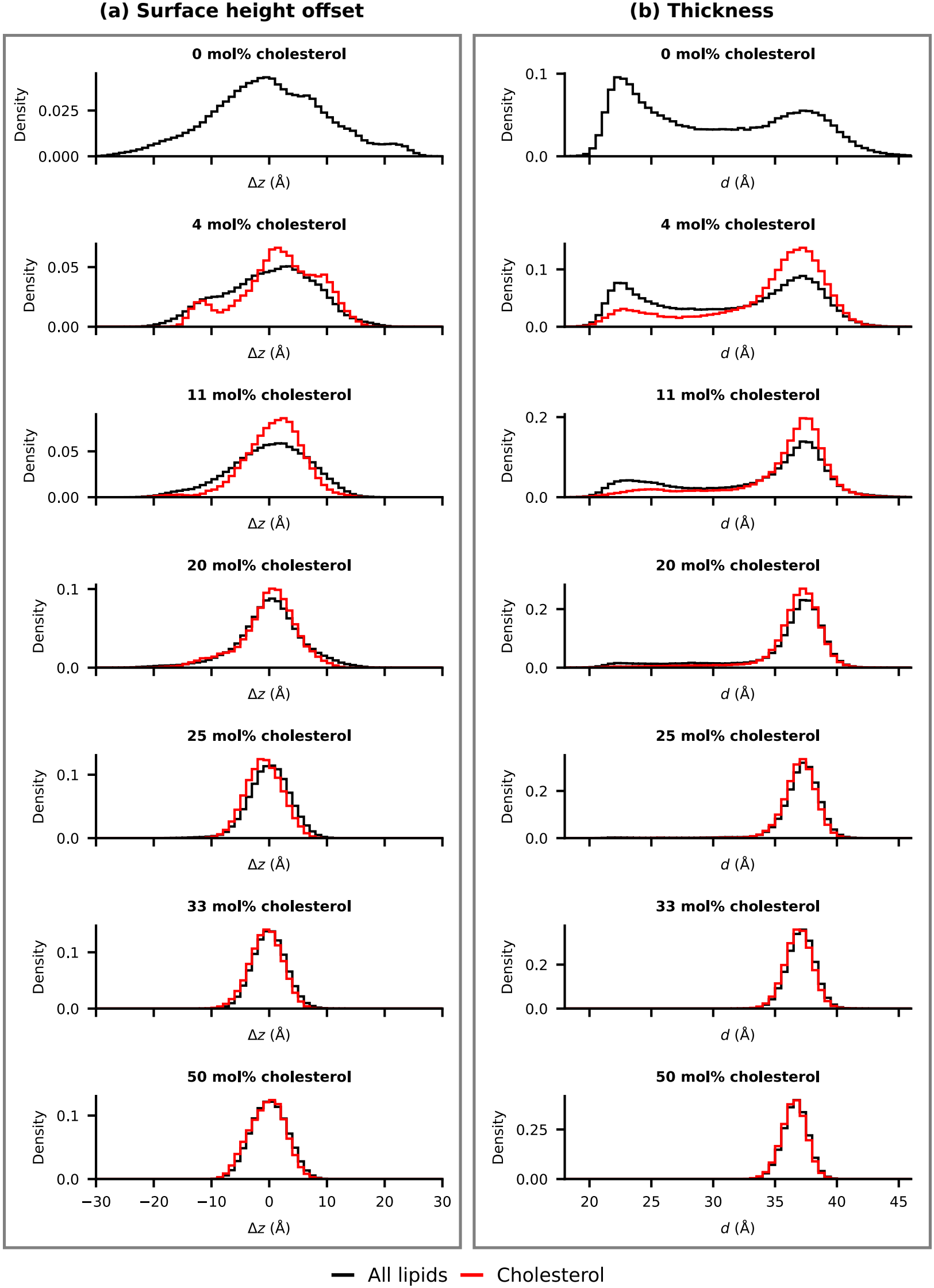
Local surface height offset, Δ*z* (a) and thickness, *d* (b) at each cholesterol O3 *xy*-position obtained using a grid-based method described in the main text. Both bilayer leaflets have been considered in the analysis. The distributions of all bilayer grid cell values are in black, whereas the distributions of local grid cell values at the cholesterol O3 *xy*-positions are in red.

**Table S3:** Number of phospholipids assigned to each motif, for all phospholipids and separately for DMPG and DMPC, at each cholesterol concentration (CHOL%). Phospholipids labelled as noise by HDBSCAN are not included.

| **All phospholipids** |  |  |  |  |  |  |  |
|  | CHOL% |  |  |  |  |  |  |
| Lipid motif | 0 | 4 | 11 | 20 | 25 | 33 | 50 |
|---|---|---|---|---|---|---|---|
| L<sub>o,s</sub> | 228 | 138 | 83 | 28 | 5 | 0 | 1 |
| L<sub>d,s</sub> | 508 | 387 | 248 | 159 | 104 | 106 | 111 |
| L<sub>d</sub> | 403 | 341 | 260 | 137 | 19 | 1 | 0 |
| L<sub>o</sub> | 2576 | 2408 | 2282 | 2137 | 2143 | 1964 | 1404 |
| L<sub>d,c</sub> | 344 | 611 | 712 | 766 | 733 | 637 | 518 |
| **DMPG** |  |  |  |  |  |  |  |
|  | CHOL% |  |  |  |  |  |  |
| Lipid motif | 0 | 4 | 11 | 20 | 25 | 33 | 50 |
| L<sub>o,s</sub> | 36 | 18 | 6 | 5 | 1 | 0 | 0 |
| L<sub>d,s</sub> | 55 | 29 | 26 | 23 | 12 | 11 | 15 |
| L<sub>d</sub> | 41 | 42 | 22 | 19 | 3 | 0 | 0 |
| L<sub>o</sub> | 240 | 227 | 217 | 199 | 210 | 182 | 137 |
| L<sub>d,c</sub> | 32 | 71 | 84 | 76 | 76 | 78 | 50 |
| **DMPC** |  |  |  |  |  |  |  |
|  | CHOL% |  |  |  |  |  |  |
| Lipid motif | 0 | 4 | 11 | 20 | 25 | 33 | 50 |
| L<sub>o,s</sub> | 192 | 120 | 77 | 23 | 4 | 0 | 1 |
| L<sub>d,s</sub> | 453 | 358 | 222 | 136 | 92 | 95 | 96 |
| L<sub>d</sub> | 362 | 299 | 238 | 118 | 16 | 1 | 0 |
| L<sub>o</sub> | 2336 | 2181 | 2065 | 1938 | 1933 | 1782 | 1267 |
| L<sub>d,c</sub> | 312 | 540 | 628 | 690 | 657 | 559 | 468 |

**Figure S6:**
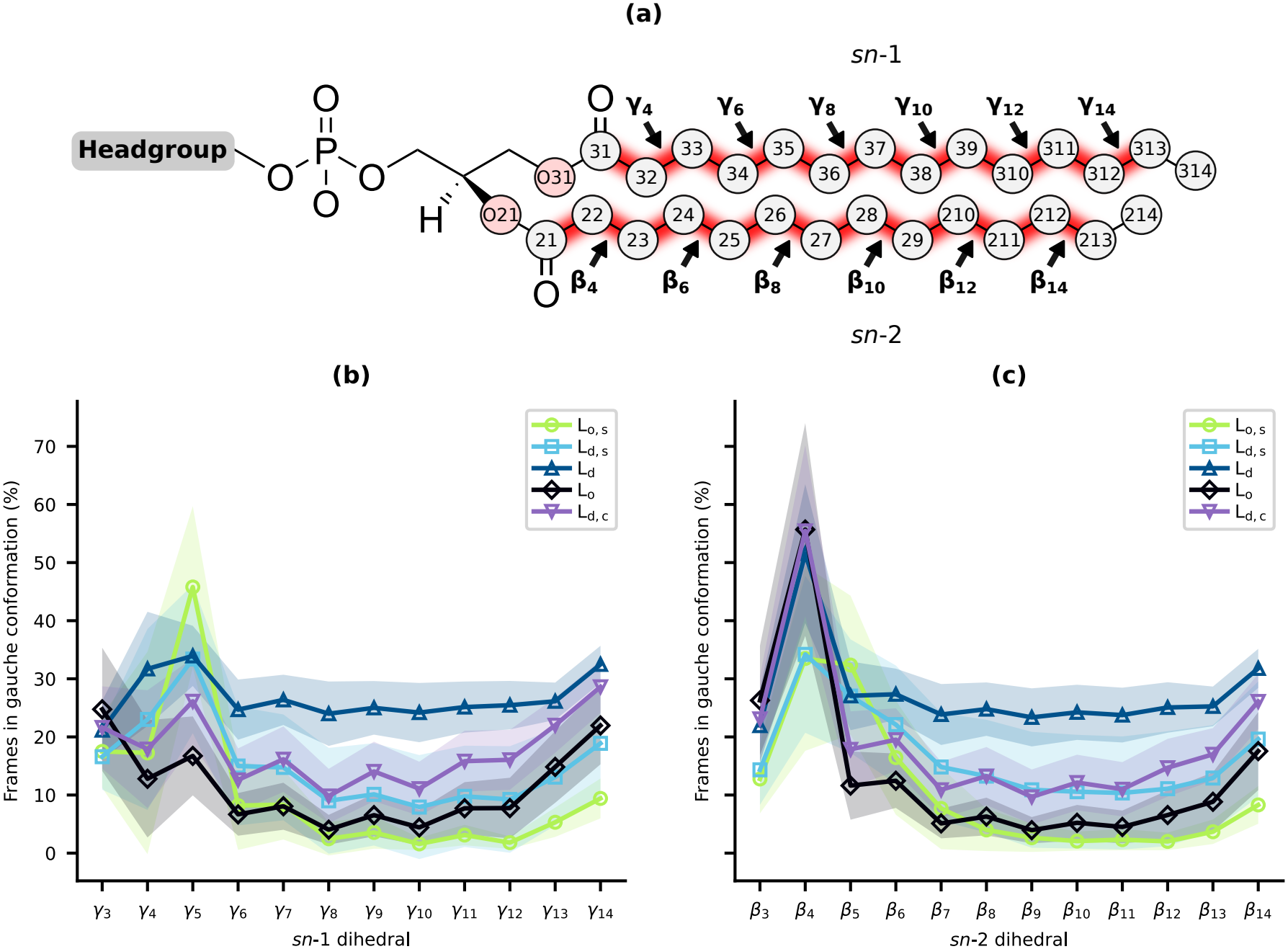
Frequency of gauche rotamers as a function of dihedral position along the phospholipid tails. The gauche frequency at each dihedral position was calculated as the percentage of simulation frames in which the angle was classified as either gauche+ (30*^◦^ ≤ ϕ ≤* 90*^◦^*) or gauche- (270*^◦^ ≤ ϕ ≤* 330*^◦^*). The results were averaged across lipids from all investigated cholesterol concentrations, while the shaded areas indicate ± standard deviation. a) Phospholipid tail atoms used in the analysis, with the analyzed dihedral positions highlighted in red and every other position annotated with arrows. b) Gauche rotamer frequencies along the *sn*-1 tail. c) Gauche rotamer frequencies along the *sn*-2 tail.

**Table S4:** Percentage of tail dihedral angles classified as gauche for each lipid conformational motif at each studied cholesterol concentration (CHOL%); based on pooled data from all systems (All systems), and based for all clustered phospholipids at each concentration (All clustered). Results are shown as a combined result for both tails and for the *sn*-1 and *sn*-2 tails separately. Values are reported as the mean ± standard deviation of the time-averaged gauche percentages across individual lipids. *: Lack of standard deviation indicates a singular value.

| **Both tails** |  |  |  |  |  |  |
|  | Lipid motif |  |  |  |  |  |
| CHOL% | L<sub>o,s</sub> | L<sub>d,s</sub> | L<sub>d</sub> | L<sub>o</sub> | L<sub>d,c</sub> | All clustered |
|---|---|---|---|---|---|---|
| 0 | 10.5 (±1.7) | 16.0 (±3.6) | 27.5 (±2.1) | 10.9 (±2.2) | 20.6 (±2.4) | 14.0 (±5.9) |
| 4 | 10.6 (±1.4) | 16.0 (±3.5) | 27.0 (±2.0) | 11.4 (±2.4) | 20.0 (±2.5) | 14.6 (±5.6) |
| 11 | 10.2 (±1.6) | 15.9 (±3.4) | 26.9 (±2.0) | 12.0 (±2.5) | 19.1 (±2.7) | 14.8 (±5.1) |
| 20 | 10.8 (±1.8) | 16.3 (±3.4) | 26.6 (±2.0) | 12.8 (±2.4) | 18.4 (±2.4) | 14.8 (±4.2) |
| 25 | 10.2 (±1.3) | 15.2 (±2.4) | 26.5 (±2.3) | 13.2 (±2.4) | 17.8 (±2.3) | 14.5 (±3.2) |
| 33 | - | 15.3 (±1.9) | *22.6 (±0.0) | 13.8 (±2.2) | 16.9 (±2.0) | 14.6 (±2.5) |
| 50 | *12.8 (±0.0) | 15.6 (±1.8) | - | 14.9 (±1.7) | 17.2 (±1.9) | 15.5 (±2.0) |
| All systems | 10.5 (±1.6) | 15.9 (±3.3) | 27.1 (±2.1) | 12.5 (±2.6) | 18.4 (±2.6) | 14.6 (±4.6) |
| ***sn*-1** |  |  |  |  |  |  |
|  | Lipid motif |  |  |  |  |  |
| CHOL% | L<sub>o,s</sub> | L<sub>d,s</sub> | L<sub>d</sub> | L<sub>o</sub> | L<sub>d,c</sub> | All clustered |
| 0 | 10.4 (±2.3) | 15.0 (±7.5) | 27.1 (±2.9) | 9.6 (±2.7) | 19.1 (±4.2) | 12.9 (±6.7) |
| 4 | 10.3 (±2.1) | 14.9 (±7.4) | 26.6 (±2.9) | 10.1 (±2.9) | 19.1 (±3.5) | 13.5 (±6.4) |
| 11 | 10.3 (±1.9) | 14.9 (±6.9) | 26.7 (±2.8) | 10.8 (±3.0) | 18.3 (±3.3) | 13.7 (±5.8) |
| 20 | 10.5 (±2.2) | 15.4 (±5.4) | 25.9 (±3.0) | 11.6 (±2.9) | 17.6 (±2.8) | 13.8 (±4.7) |
| 25 | 11.0 (±1.1) | 15.4 (±3.7) | 25.9 (±3.0) | 12.1 (±2.8) | 17.2 (±2.7) | 13.5 (±3.7) |
| 33 | - | 15.1 (±2.4) | *23.9 (±0.0) | 12.8 (±2.6) | 16.3 (±2.4) | 13.7 (±3.0) |
| 50 | *14.6 (±0.0) | 15.5 (±2.4) | - | 14.0 (±2.1) | 16.7 (±2.3) | 14.8 (±2.5) |
| All systems | 10.4 (±2.2) | 15.1 (±6.5) | 26.7 (±2.9) | 11.4 (±3.1) | 17.7 (±3.2) | 13.6 (±5.2) |
| ***sn*-2** |  |  |  |  |  |  |
|  | Lipid motif |  |  |  |  |  |
| CHOL% | L<sub>o,s</sub> | L<sub>d,s</sub> | L<sub>d</sub> | L<sub>o</sub> | L<sub>d,c</sub> | All clustered |
| 0 | 10.7 (±2.7) | 17.0 (±7.9) | 27.9 (±2.9) | 12.2 (±3.0) | 22.0 (±4.0) | 15.1 (±6.6) |
| 4 | 10.8 (±2.0) | 17.2 (±7.8) | 27.4 (±2.7) | 12.7 (±3.1) | 20.9 (±3.2) | 15.6 (±6.1) |
| 11 | 10.1 (±2.5) | 16.9 (±7.6) | 27.1 (±2.7) | 13.3 (±3.1) | 19.9 (±3.3) | 15.8 (±5.5) |
| 20 | 11.0 (±2.7) | 17.2 (±6.2) | 27.3 (±2.4) | 13.9 (±2.9) | 19.2 (±3.0) | 15.9 (±4.6) |
| 25 | 9.4 (±1.6) | 15.1 (±3.4) | 27.1 (±2.5) | 14.3 (±2.9) | 18.5 (±2.7) | 15.4 (±3.5) |
| 33 | - | 15.5 (±2.7) | *21.3 (±0.0) | 14.8 (±2.6) | 17.5 (±2.5) | 15.5 (±2.8) |
| 50 | *10.9 (±0.0) | 15.8 (±2.2) | - | 15.8 (±2.1) | 17.7 (±2.2) | 16.3 (±2.3) |
| All systems | 10.6 (±2.5) | 16.8 (±7.0) | 27.5 (±2.8) | 13.7 (±3.1) | 19.2 (±3.3) | 15.6 (±5.0) |

**Figure S7:**
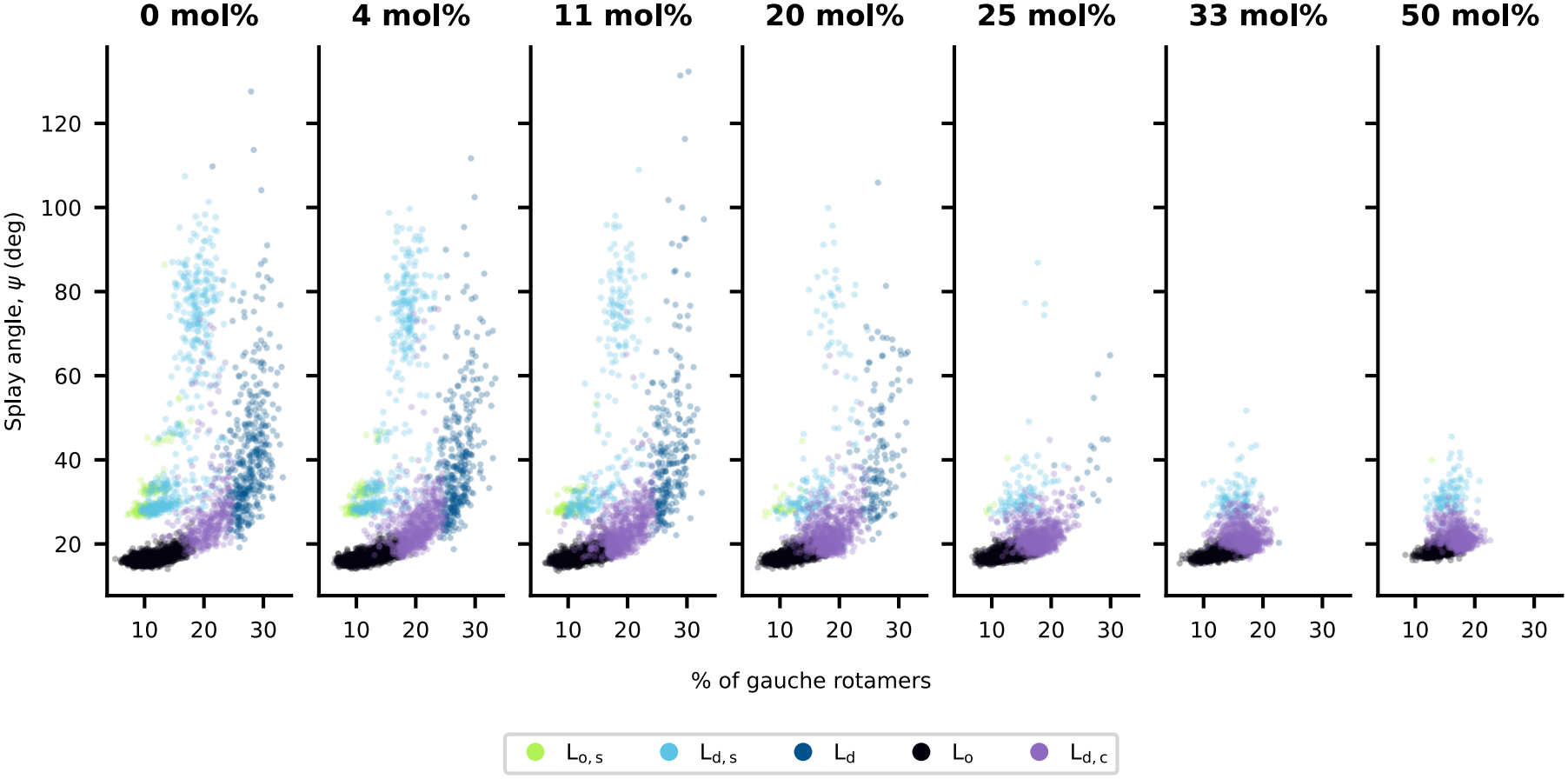
Lipid tail splay angle as a function of tail order (*i.e.,* the percentage of gauche rotamers in the *sn*-1 and *sn*-2 tails). Each point represents a lipid-specific time-averaged value at a given cholesterol concentration and is colored according to the lipid motif classification.

**Figure S8:**
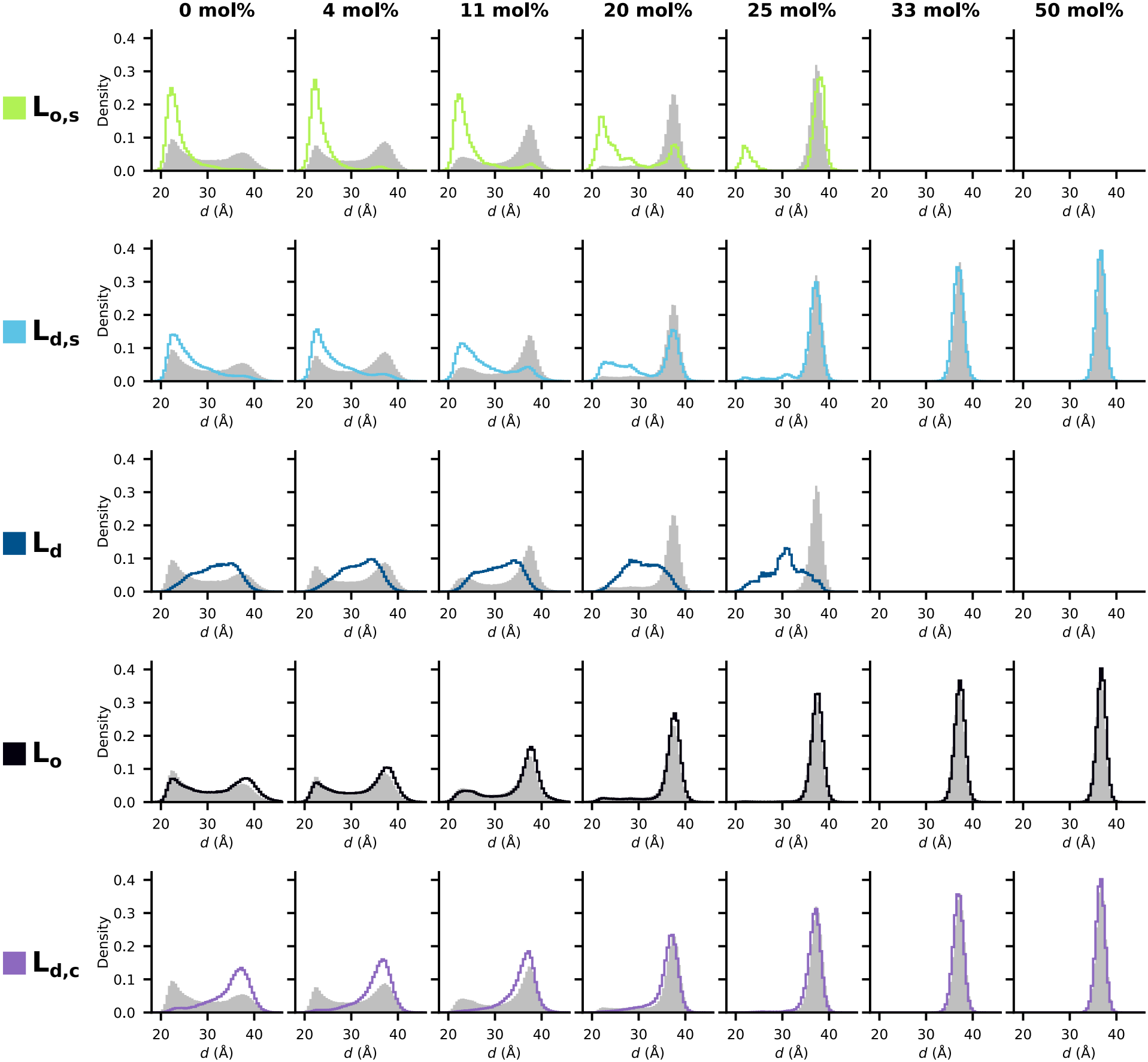
Distributions of local membrane thickness values (*d*) at the grid cells sampled at phospholipid central C2 atom *xy*-positions at each cholesterol concentration (0 to 50 mol%). The local values have been plotted for each lipid motif (L_o,s_, L_d,s_, L_d_, L_o_, and L_d,c_) with respective colors, while the overall distribution of all membrane thickness values have been plotted as gray filled histograms. The *d* values have been computed using a grid-based method described in the main text.

**Figure S9:**
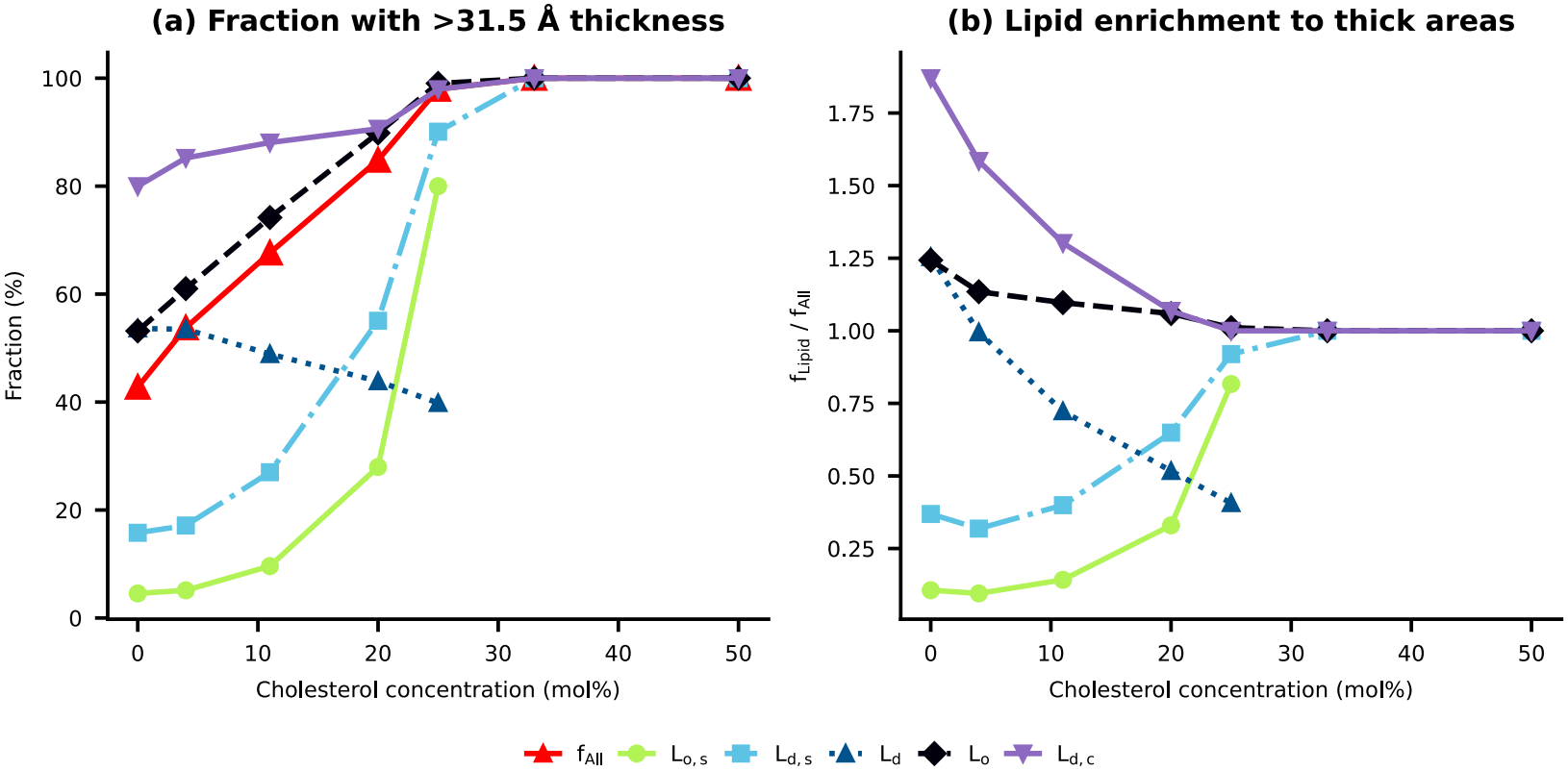
Lipid enrichment to thick membrane regions (defined as *d*>31.5 Å) based on the grid-based data shown also in Fig. S8. a) Fraction of membrane grid cells (f_All_) and fraction of phospholipid C2 atom positions associated with membrane thickness values exceeding 31.5 Å, plotted separately for each lipid motif (L_o,s_, L_d,s_, L_d_, L_o_, and L_d,c_). b) Phospholipid enrichment to membrane regions associated with high thickness; L_d,c_ are enriched to thick regions, whereas the splayed motifs (L_o,s_ and L_d,s_) localize more to the thin regions. The enrichment ratio has been calculated by dividing the fraction of phospholipid positions associated with thick regions with overall fraction of membrane grid cells with high thickness (f_Lipid_ / f_All_).

**Figure S10:**
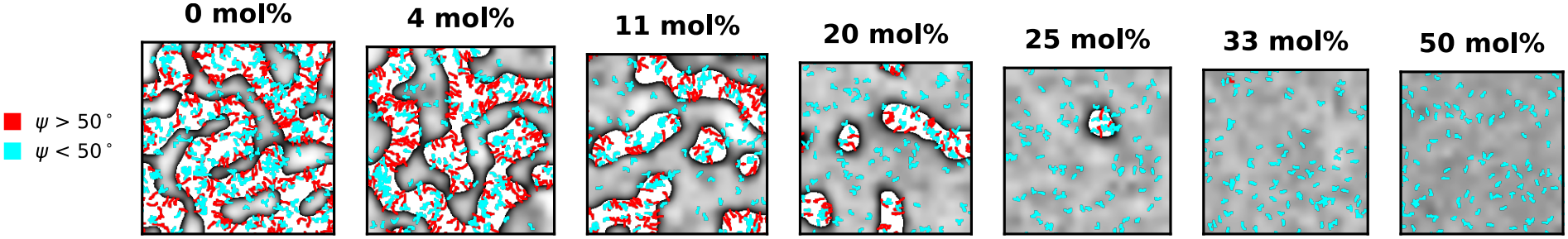
Average *xy*-positions of L_d,s_ lipids plotted on to the membrane thickness maps at each cholesterol concentration. Red lipids have a high splay angle (*ψ* > 50*^◦^*), whereas the cyan-colored lipids have a moderate splay angle (*ψ* < 50*^◦^*). Areas with a membrane thickness below 31.5 Å are colored white.

**Figure S11:**
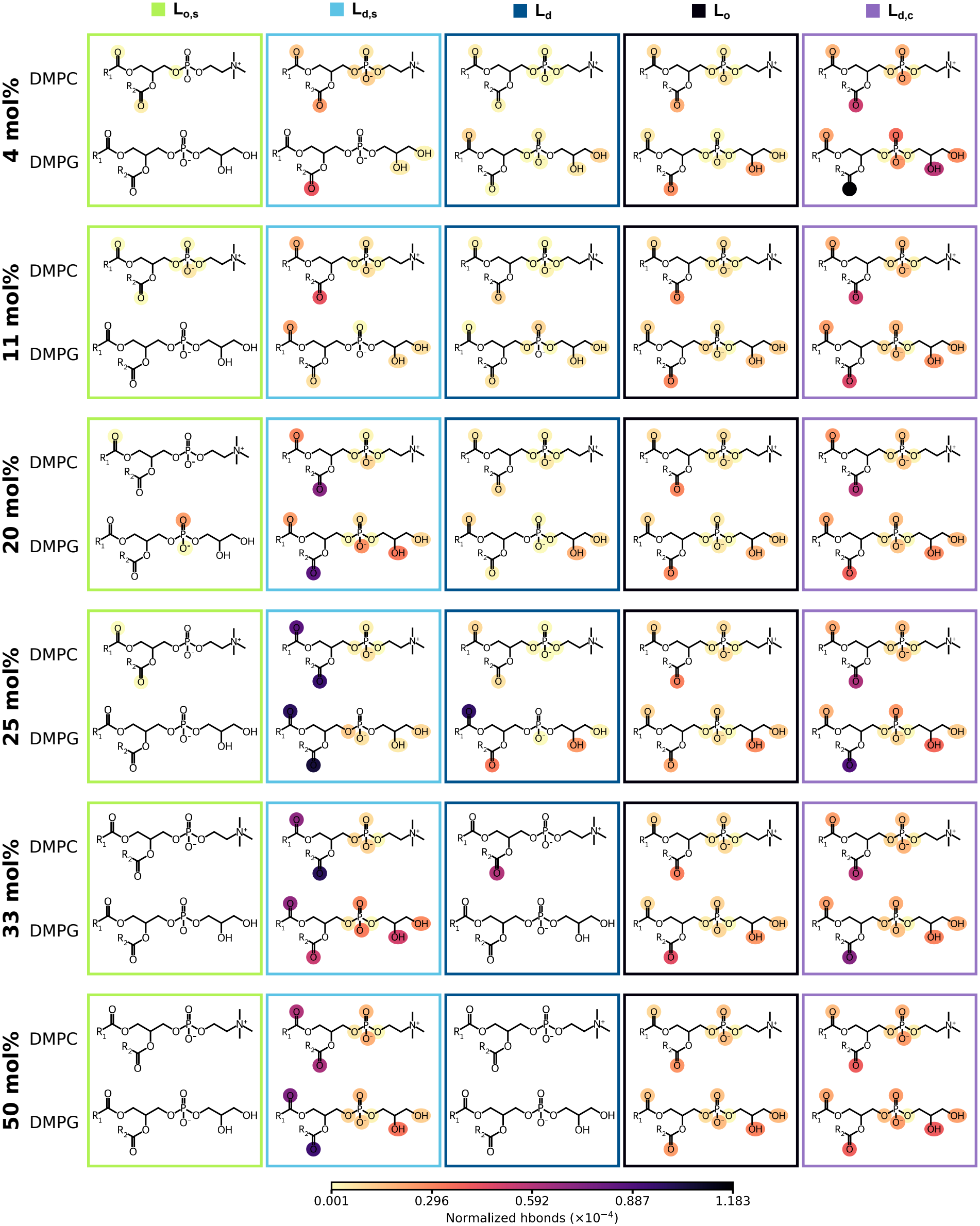
Time-averaged number of hydrogen bonds formed by oxygen atoms or hydroxyl groups in the phospholipid headgroup. The values have been normalized both with the number of lipid motifs for DMPG and DMPC separately and the number of cholesterol molecules in the system.

**Figure S12:**
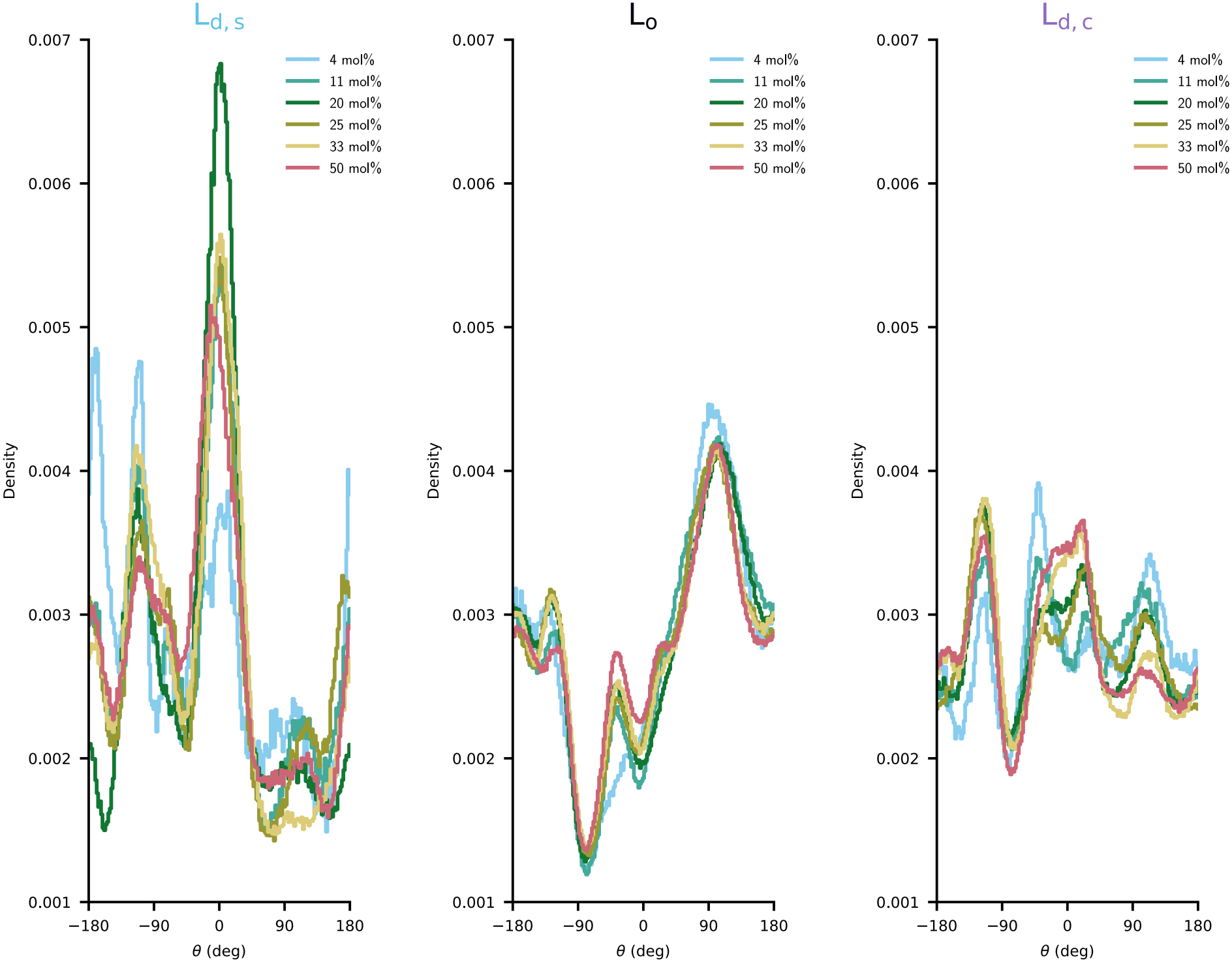
Two-dimensional polar angle distributions of phospholipid C2 atoms within 6 Å of the cholesterol C13 atom at 4, 11, 20, 25, 33, and 50 mol% cholesterol. The distributions are reported separately L_d,s_, L_o_, and L_d,c_ motifs.

**Figure S13:**
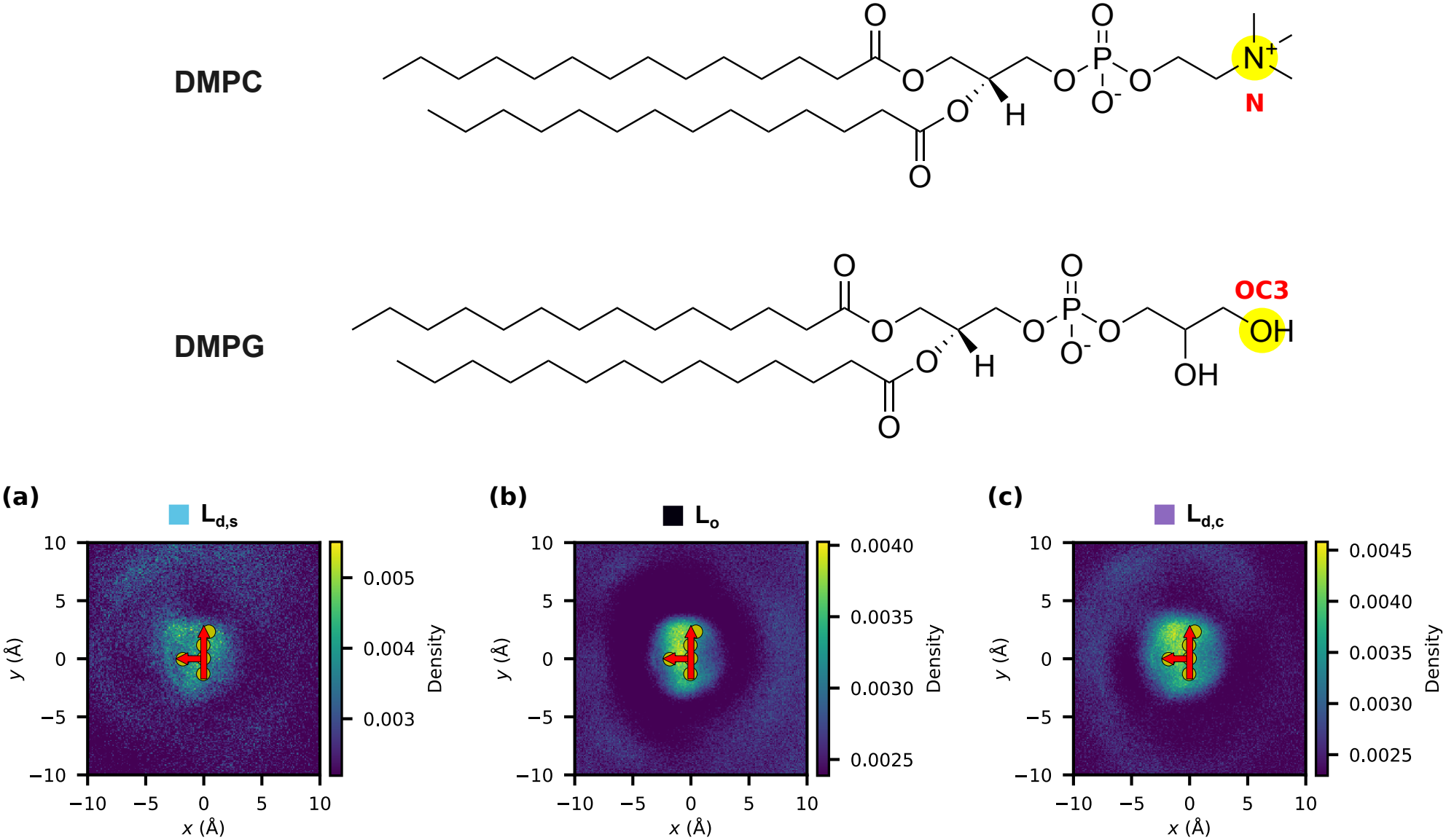
Pooled two-dimensional distributions of phospholipid headgroup atoms (defined as N for DMPC and OC3 for DMPG) around cholesterol C13 atom were quantified to assess the umbrella coverage from the phospholipid headgroup [4] in the system containing 33 mol% cholesterol. It does not quantify headgroup coverage or solvent exposure of cholesterol. The distributions are shown separately for phospholipids classified as a) L_d,s_, b) L_o_, and c) L_d,c_.

## Notes

### Competing Interest Statement

The authors have declared no competing interest.

